# Complex relationships between subterranean habitat usage and extinction risk in mammals

**DOI:** 10.64898/2026.12.11.773403

**Authors:** Sarah Saxton Strassberg

## Abstract

Mammalian fossoriality has been posited as a universal buffer against extinction. However, reduction of this complex ecology to binary or simple categorical traits obscures the effects of specialization—a risk factor or evolutionary dead-end in many animal systems—and oft-ignored axes of subterranean habitat usage, including appropriation of pre-existing burrows or crevices (“exploitative fossoriality”). I collected novel trait data for 3 542 extant non-volant, terrestrial mammal species, including 1 693 rodent species, and used Bayesian hierarchical models to investigate the relationships between degree of specialization for both digging and exploitative fossoriality and extinction susceptibility (proxies: IUCN Red List status, population trends) while controlling for body size, geographic range area, and phylogeny. Moderate degrees of specialization for both digging and exploitative fossoriality confer significant protective effects against elevated extinction risk, and these patterns tend to be strongest in rodents. The non-linear and clade-specific relationships between specialization for underground habitat usage and extinction susceptibility indicates a need for a heterogeneous approach to studying and conserving mammals that access subterranean habitats by digging and/or exploiting pre-existing resources.

## Introduction

Understanding the factors contributing to extinction susceptibility is crucial as anthropogenic climate change, land use shifts, and targeted or indirect extermination of species proceed. Extrinsic (e.g., exposure to urban development, introduced predators) and intrinsic (e.g., physiological constraints) characteristics can elevate risk (Otto *et al*., 2015; Bellard *et al*., 2021), but broad-scale effects of ecology on extinction likelihood are poorly understood, especially in tetrapods. Some mammal-focused studies indicate certain ecologies as protective or risk-inducing, but few have incorporated behavioural complexity beyond simple binaries (e.g., “burrowing” vs. “non-burrowing”), broad categorizations (e.g., “arboreal”), or usage of body size or similar traits as ecological proxies (Cardillo *et al*., 2005; Davidson *et al*., 2009; Polishchuk *et al*., 2015; Smits, 2015; Pinkert *et al*., 2025). Furthermore, accounting for phylogenetic covariance is rare, despite strong correlations between ecology and phylogeny or phylogenetically conserved traits, including body size (Gómez *et al*., 2010). Because ecology is multivariate and complex, retaining nuance is necessary for achieving a comprehensive understanding of the mechanisms underlying the ecology-extinction risk relationship.

Mammalian usage of the subterranean habitat is especially interesting in the context of extinction susceptibility. Many mammal species are fossorial (i.e., they excavate earthbound substrate), and degree of specialization for digging varies from occasional movement of topsoil to burrowing as the primary mode of locomotion. Fossorial behaviours can improve survivorship by providing access to favourable microhabitats, shielding against predation and climatic extremes, and protecting offspring, and have been suggested to reduce mammalian extinction risk broadly, particularly in harsh or unstable environments (Liow *et al*. 2008; Casanovas-Vilar *et al*., 2008; Liow *et al*. 2009; Davidson *et al*., 2009; Pinkert *et al*., 2025). For instance, the subterranean lifestyle of the Mount St. Helens northern pocket gophers (*Thomomys talpoides*) facilitated their survival and proliferation after the 1980 eruption (Andersen, 1982; Lovett, 2000). In an era of rapid climate change, it is intuitive to hypothesize that fossoriality could indeed confer universal protection. However, in some regions (e.g., Australia), fossorial mammals are at elevated risk, possibly due to unique susceptibility to changing fire regimes or other anthropogenic shifts (Fleming *et al*., 2013), suggesting a more complex relationship between digging and extinction susceptibility.

Active substrate excavation is not the only axis of mammalian subterranean habitat usage. Numerous mammal species utilize pre-existing burrows, rock crevices, or similar resources in conjunction with or instead of actively digging, behaviours hereafter referred to as “exploitative fossoriality.” Species exhibit varying degrees of dependence on and specialization for usage of such pre-existing subterranean resources. For example, talus-dwelling pikas (*Ochotona* spp.) rely upon rock crevices and natural openings for shelter (Smith, 2008; Reese *et al*., 2013), and the black-footed ferret (*Mustela nigripes*) is highly dependent on prairie dog (*Cynomys* spp.) burrows, in which it hunts, shelters, and reproduces (Hillman and Clark, 1980). By contrast, meerkat (*Suricata suricatta*) colonies opportunistically utilize and modify other animals’ burrows but readily dig their own (Strandburg-Peshkin *et al*., 2019), and the Virginia opossum (*Didelphis virginiana*) occasionally shelters and rears young in other species’ burrows but also frequently uses non-subterranean spaces (e.g., tree holes) (Hossler *et al*., 1994). Because exploitative fossorial behaviours are often either lumped with “true” fossoriality, despite not necessitating active substrate excavation, or are ignored in comparative ecological studies, their prevalence across mammalian clades and impact on extinction susceptibility remain enigmatic.

Especially during times of environmental upheaval and elevated extinction, ecological generalist taxa are expected to resist extinction better than specialists (Brown, 1984; Safi and Kerth, 2004; Munday, 2004; Gómez Cano *et al*., 2013; Pratchett *et al*., 2016; see Vázquez and Simberloff, 2002 for further discussion). Axes of ecological specialization are also frequently posited as macroevolutionary dead-ends and eventual facilitators of extinction in animal clades (Williams *et al*., 2009; Nürnberg and Aberhan, 2015; Day *et al*., 2016; Raia *et al*., 2016; see Holmes, 1977 for a potential refutation). Burrowing specialization is a possible evolutionary dead-end in snakes but not lizards (Cyriac and Kodandaramaiah, 2018), suggesting that macroevolutionary dynamics and extinction-related implications of subterranean lifestyles may be clade-specific or otherwise heterogeneous. Such macroevolutionary trends remain unexplored in mammals, meriting a closer look at the relationship between degree of subterranean specialization and extinction susceptibility and the potential drawbacks of underground lifestyles (e.g., limited dispersal ability, reliance on specific soil qualities) (Marcy *et al*., 2013). Furthermore, deep time diversification dynamics and human-driven declines are very different (Smits, 2015), and the intensity and pervasiveness of anthropogenic effects may undermine macroevolutionary trait differences associated with extinction risk disparity on broader time scales.

Fossorial mammals are ecosystem engineers that promote nutrient cycling, soil structure maintenance and restoration, and overall ecosystem functioning (Ceballos *et al*., 1999; Mullan Crain and Bertness, 2006; Eldridge and James, 2009; Corenblit *et al*., 2021), which underscores the need for understanding how digging and other subterranean behaviours affect extinction susceptibility. I surveyed ecology and behaviour across extant non-volant terrestrial mammals, resulting in novel trait data for 3 542 species. I explored the impact of degree of specialization for true and exploitative fossoriality on non-Data Deficient (DD) International Union for Conservation of Nature (IUCN) Red List status and population trends (i.e., stable vs. decreasing) by performing Bayesian phylogenetic regressions and controlling for body size and geographic range area. To test whether increasing specialization for the subterranean habitat has a significant effect on quality of knowledge of species risk status, I conducted similar regressions with data deficiency and known/unknown population trend status as the respective responses. To determine the degree to which rodents, the most phylogenetically and ecologically diverse mammalian clade (∼40% of all mammal species, ∼48% of my dataset), drive overall patterns, I compared these relationships across all sampled species, rodents, and non-rodents.

## Material and Methods

### Species trait data

4 425 extant species representing ∼90% of non-volant terrestrial mammal diversity were surveyed; 3 542 had ecological data appropriate for inclusion in this study. Semiaquatic (e.g., pinnipeds) and gliding taxa were included because they utilize the terrestrial habitat at least secondarily, and their inclusion maximizes sampled ecological and taxonomic diversity. Chiropterans, cetaceans, and sirenians were excluded.

Ecological data were collected using keyword searches conducted on major reference literature (e.g., *Handbook of the Mammals of the World*, *Walker’s Mammals of the World* 6th Edition) and primary literature (e.g., ecological and behavioural studies, species descriptions), supplemented with online database information (GBIF, IUCN Red List, Animal Diversity Web) (Parr *et al*., 2005; Lane and Edwards, 2007). Keywords for true fossoriality included “digging,” “burrowing,” soil “excavation”, “tunneling,” “(semi-)fossorial,” and related terms (see Supplement). If source(s) described digging as important to one or more major aspects of a species’ ecology (e.g., feeding/foraging, resting, evading predation, reproducing, traveling), the species was considered fossorial. Purely anecdotal or conjectural data in the absence of behavioural or ecological data (e.g., speculation that the scansorial and arboreal *Margaretamys elegans* might also dig given its long claws (Musser, 1981)) were not regarded as evidence for fossoriality. Movement of aquatic or non-earthbound substrate (e.g., tamanduas excavating tree material, walruses moving ocean floor sediments) was not classified as fossoriality. If burrows or holes were known to belong to a species but researchers have not directly observed excavation (e.g., *Chrotomys* spp.) the species was considered fossorial (*Handbook of the Mammals of the World* Vol. 7, pp. 672-673; L. R. Heaney, personal communication, 2025).

Species were binned into four degrees of specialization for true fossoriality (Fig. 1). If no sources described a species regularly digging, and/or source(s) remarked upon an absence of digging, the species was considered non-fossorial (e.g., pronghorn (*Antilocapra americana*), southern flying squirrel (*Glaucomys volans*)). A species was classified as a surface scratcher if it excavates topsoil or otherwise digs on the surface but does not dig its own burrow nor modifies other species’ burrows or similar pre-existing resources. Examples include the brush-tailed bettong (*Bettongia penicillata*) and the wild boar (*Sus scrofa*), both of which excavate foraging holes and shallow scrapes for nest sites. If a species excavates burrows and/or regularly modifies pre-existing burrows or similar resources, regardless of whether it also digs on the surface, it was classified as a burrower (e.g., prairie dogs (*Cynomys* spp.), long-beaked echidnas (*Zaglossus* spp.), the red fox (*Vulpes vulpes*)). Although the “burrower” category is broad, many species lack data regarding the exact amount of time they spend digging or in burrows and/or the degree to which their morphology is adapted for digging, which makes it difficult to split this category without sacrificing sample size. For example, Krebs’s fat mouse (*Steatomys krebsii*) is described as “excavat[ing] burrows” (*Handbook of the Mammals of the World* Vol. 7, p. 203), but the relative importance of burrowing to its lifestyle is uncertain. Finally, species described as spending the vast majority of their time digging or otherwise underground and exhibiting substantial morphological and physiological adaptations for fossoriality were classified as subterranean. Examples include the European mole (*Talpa europaea*), golden moles (Chrysochloridae), and the naked mole-rat (*Heterocephalus glaber*).

**Fig. 1:**
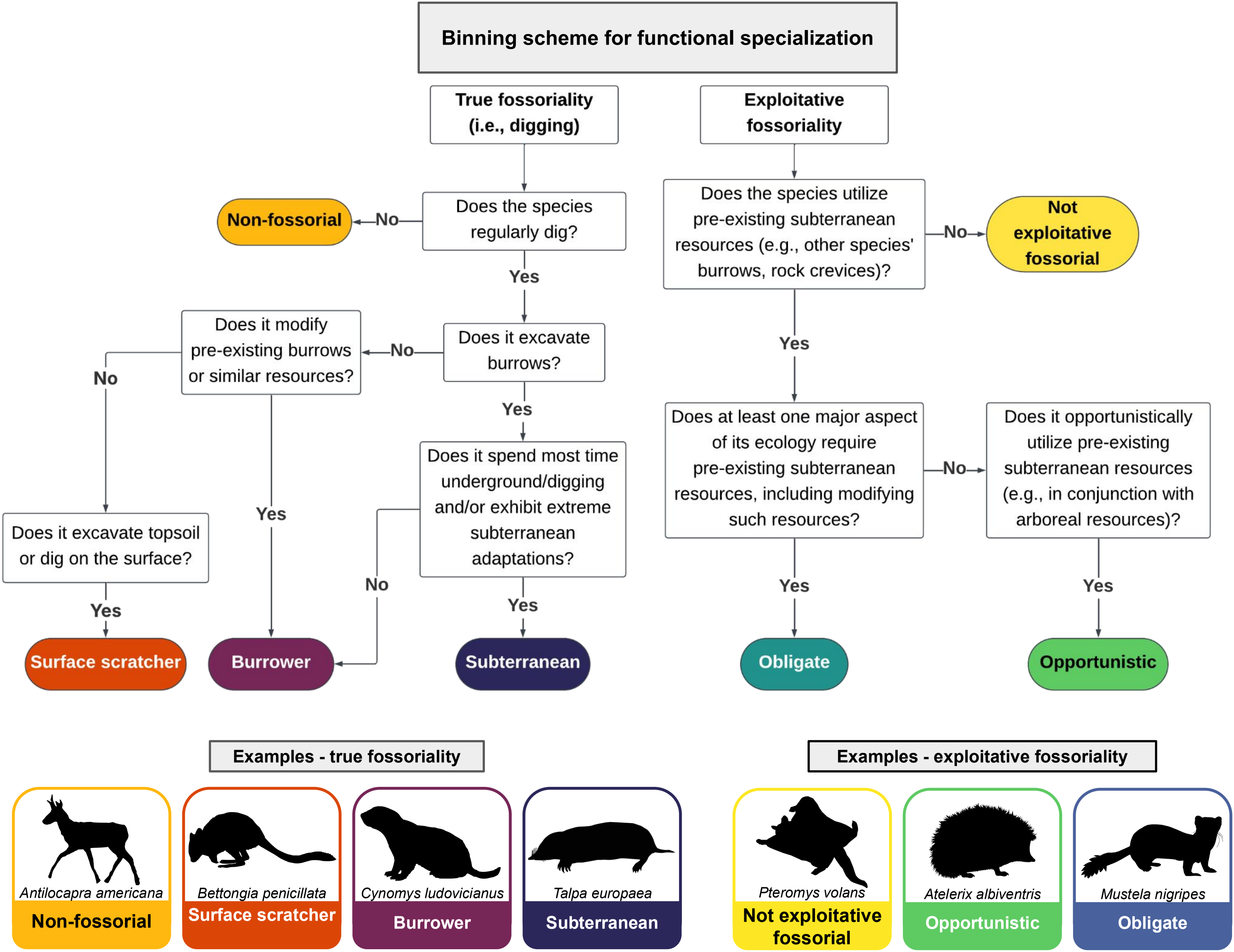
Binning schemes for degree of true and exploitative fossorial specialization, with examples. All silhouettes sourced from Phylopic under a creative commons license. Alt text: Flowchart describing binning schemes for degree of specialization for digging and exploitation of pre-existing subterranean resources, with one example species for each category.

Keywords for exploitative fossoriality included “using/stealing/taking advantage of” “(pre-)existing” or “other species’ burrows,” “rock crevices,” “cracks” in rocks or soil, or “holes in the ground,” and related terms (see Supplement). Three bins of specialization for exploitative fossoriality were established (Fig. 1). If no sources described a species exhibiting exploitative fossorial tendencies and/or source(s) noted absence of such behaviours, it was considered not exploitative fossorial. If at least one major aspect of a species’ ecology requires access to pre-existing underground resources, even if the species modifies such structures, it was classified as an obligate exploitative fossor. For instance, the black-footed ferret almost exclusively utilizes— and can modify—prairie dog burrows for foraging, sheltering, and rearing young, Glover’s pika (*Ochotona gloveri*) is restricted to areas in which rock crevices and natural rock pile openings provide shelter, and the mountain cottontail (*Sylvilagus nuttallii*) relies upon rock crevices and other species’ burrows for shelter and den sites (*Handbook of the Mammals of the World* Vol. 1, p. 652; Vol. 6, pp. 33, 116). A species was classified as opportunistically exploitative fossorial if it uses pre-existing subterranean resources but no major aspect of its ecology relies solely upon access to them (e.g., if it also uses arboreal spaces). Examples include the four-toed hedgehog (*Atelerix albiventris*), which can shelter in rock crevices, pre-existing holes in the ground, or under logs or grasses, the northern birch mouse (*Sicista betulina*), which constructs nests in other species’ burrows, self-excavated burrows, or in tree holes or rotten logs, and the cheetah (*Acinonyx jubatus*), which can use pre-existing burrows, thickets, or clumps of grass as birthing sites (*Handbook of the Mammals of the World* Vol. 1, p. 155; Vol. 7, p. 30; Vol. 8, p. 322). True and exploitative fossoriality represent complementary, non-exclusive axes of subterranean habitat usage. Many species can excavate burrows and/or topsoil but readily utilize pre-existing resources when available, whereas others modify existing burrows or crevices but never dig their own.

Mean head-and-body length data (in meters) were sourced from reference literature, databases, and species descriptions and used as a body size estimate. This measurement was chosen because it was more consistently available than other body size metrics (e.g., body mass, lifespan). If species subgroups (e.g., sexes, subspecies) differed in head-and-body length, the mean of all groups was used.

Geographic range size was estimated by generating convex hulls in QGIS v.3.40 from extant GBIF species occurrence data using the “Minimum Bounding Geometry” tool. Hull area was calculated in square degrees of latitude and longitude using the “Basic Statistics for Fields” tool. This approach was chosen over usage of published IUCN range maps or similar resources to maximize reproducibility, model assumption transparency, and accuracy for data-rich and narrowly distributed species, as well as to minimize redundancy and circularity with IUCN Red List status. Occurrences well outside native ranges documented by expert sources, which often result from reports of captive or invasive specimens, misidentifications, or incorrect coordinate imputation, were excluded. For species with multiple geographically distinct ranges (e.g., gray wolf (*Canis lupus*) populations in North America and Eurasia), a separate convex hull was generated for each distinct range, and total range size was calculated by summing the areas of all hulls.

Diet and similarly complex traits were not examined because they are highly multivariate (Wisniewski *et al*., 2023) and difficult to compare across clades. Furthermore, evidence for phylogenetic dietary niche conservatism in mammals may depend on data sources and metrics used (Olalla-Tárraga *et al*., 2016), complicating taxonomically broad investigations. The relationships between such complex traits and fossorial behaviours merit future inquiry.

### Extinction risk proxies

IUCN Red List statuses and population trends were drawn from the IUCN database (iucnredlist.org). Species in the original Upham *et al*. (2019) mammalian phylogeny listed as Extinct (109 species) or Extinct in the Wild (two species) were excluded. Species listed as Data Deficient (DD) by the IUCN were included, but unevaluated species were excluded. Population trends included “Stable,” “Increasing,” “Decreasing,” and “Unknown,” and because only 72 species had “Increasing” trends, “Increasing” was included in the “Stable” category.

Phylogeny

RStudio v2024.04.2 with R v4.4.1 was used for all statistical analyses. 10 000 trees containing the 3 542 data-rich species were randomly drawn from the posterior distribution of the total phylogeny (Upham *et al*., 2019). A maximum clade credibility (MCC) tree was generated using BEAST TreeAnnotator v10.5.0, with the first 2 000 trees discarded as burn-in. Due to very slight loss of numeric precision, the tree was re-ultrametricized using the force.ultrametric function in the ape package, and phylogenies of the rodent (1 693 species) and non-rodent (1 849 species) subsets were generated using the keep.tip function (Paradis and Schliep, 2018).

### Bayesian regressions

258 species (7.28% of the dataset) were missing body size data and 646 species (18.24% of the dataset) lacked geographic range size data, so missing data were imputed using the Rphylopars package (Goolsby *et al*., 2015) to maximize sample size and predictive power. The performance of multiple phylopars models (Brownian motion, Ornstein-Uhlenbeck, lambda, and star) was compared using Akaike information criterion (AIC) values. Because the lambda model had a substantially lower AIC (11 330.91) than the others (15 188.73 for Brownian motion, 17 419.72 for star, and 1 142 242.71 for Ornstein-Uhlenbeck), the imputed values from this model were used. Although uncertainty is inherent to missing data imputation, inclusion of measurement error or within-between decompositions in subsequent regressions resulted in prohibitive model complexity, as evidenced by lack of convergence and insufficient posterior sampling. I therefore excluded measurement error and variance terms. Interaction terms were also excluded because their inclusion would require more data than are available.

Four sets of Bayesian phylogenetic regressions were conducted in the brms package (Bürkner, 2017), with data deficiency (binary), non-DD IUCN Red List status (ordinal), and population trend (two binary regression groups: unknown vs. known; stable vs. decreasing) as the response variables. Bernoulli families were used for binary regressions, and a cumulative probit family was used for non-DD Red List status regressions. Each model was run on the entire sample, the rodent subset, and the non-rodent subset.

Head-and-body length and geographic range area were log-transformed, then z-scored. Phylogenetic relatedness in the form of a correlation matrix was included as a random effect. Degrees of specialization for both true and exploitative fossoriality were coded as unordered to simplify models, improve result interpretability, and reflect the possibilities that lineages may not evolve neatly through each state and reversals may occur. The fossil record documents examples of increasing fossorial specialization (e.g., the talpoid Proscalopidae, whose subterranean specialization peaked in its youngest representative, *Mesoscalops* (Barnosky, 1981)), but not all digging lineages reflect this pattern. For instance, entoptychine gophers and cistecephalid dicynodonts exhibit substantial mosaicism in degree of fossorial specialization over time (Calede *et al*. 2019; Angielczyk *et al*., 2019; Abbott *et al*., 2025).

### Our models took the form

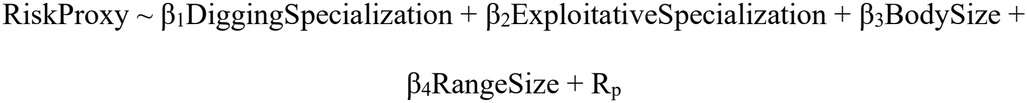

where β_1_ is the effect of degree of specialization for true fossoriality on the response variable, β_2_ is the effect of degree of specialization for exploitative fossoriality, β_3_ is the effect of head-and-body length, β_4_ is the effect of geographic range area, and R_p_ is the phylogenetic random effect. Intercept priors for each regression were chosen based on observed response category prevalence. Eight priors from the normal and Student families were tested using prior predictive checks, and the prior that most closely resembled the observed data was adjusted until the simulated data best approximated the empirical distribution. Priors tested include: normal(0, 1), normal(0, 1.5), normal(0, 2), normal(0, 0.5), Student(3, 0, 1), Student(3, 0, 2), Student(3, -0.5, 1.5), and Student(3, 0, 3). See Table 1 for intercept priors chosen for each model and Supplementary Figs. 1–4 for intercept-only prior predictive checks. Normal(0, 1) priors were selected for predictors, covariates, and the phylogenetic random effect. Four chains with 4 000 iterations, including 2 000 iterations of burn-in, were run for each model.

**Table 1:** Selected intercept priors for each model.

| Response | Dataset | Intercept Prior |
|---|---|---|
| Data deficiency | All taxa | Normal(-2, 1) |
| Data deficiency | Rodents | Normal(-1.75, 1) |
| Data deficiency | Non-rodents | Normal(-2.5, 1) |
| Non-DD IUCN Red List status | All taxa | Normal(1.5, 1.25) |
| Non-DD IUCN Red List status | Rodents | Normal(2, 1.25) |
| Non-DD IUCN Red List status | Non-rodents | Normal(1.25, 1.25) |
| Known/unknown population trend | All taxa | Normal(-0.55, 1) |
| Known/unknown population trend | Rodents | Normal(-0.2, 1) |
| Known/unknown population trend | Non-rodents | Normal(-1, 1) |
| Stable/decreasing population trend | All taxa | Normal(0.3, 1) |
| Stable/decreasing population trend | Rodents | Normal(-0.5, 1) |
| Stable/decreasing population trend | Non-rodents | Normal(1, 1) |

Model convergence and fit were evaluated in multiple ways. General model fit was assessed using posterior predictive check plots, in which 500 random draws from the posterior were compared to the empirical counts of the response categories (Supplementary Figs. 6–9). Chain convergence was confirmed using the Gelman-Rubin Rhat statistic (Gelman and Rubin, 1992). Leave-one-out (LOO) cross-validation was conducted on each model to assess performance, and Pareto-k scores for each species were extracted (Vehtari *et al*., 2016). Elevated Pareto-k scores (> 0.7) indicate high-leverage observations, and many high Pareto-k values can indicate model misspecification or poor fit (Vehtari *et al*., 2016). For the purposes of this study, Pareto-k score values less than 0.55 were considered good, values between 0.55 and 0.7 were considered moderate, and values greater than 0.7 were considered poor. For binary regressions, conditional and marginal Bayes R^2^ were calculated using the r2_bayes function in the performance package (Lüdecke *et al*., 2021).

89% credible intervals (CIs) of conditional effect sizes were used to assess the significance of the effects of the predictor variables (i.e., degrees of specialization for true and exploitative fossoriality) on each response. An effect was considered significant if its 89% CI excluded zero, and it was considered not significant if its 89% CI included zero. Posterior distributions of effect sizes and 89% CIs were visualized as half-eye plots generated using the ggdist and tidybayes packages (Kay, 2018; Kay, 2020).

## Results

### Trait data and risk proxies

1 260 species (35.6% of sampled taxa) are fossorial, of which 154 are surface scratchers, 874 are burrowers, and 232 are subterranean. 612 species (17.3%) are exploitative fossorial, of which 380 are opportunistic and 232 are obligate. 288 species are both truly and exploitatively fossorial. True fossoriality is much more common among rodents; 50.1% of rodent species (849 spp.) and 22.2% of non-rodent species (411 spp.) regularly dig. Conversely, exploitative fossoriality is slightly more common among non-rodents (343 spp., or 18.6%) than rodents (269 spp., or 15.9%).

Quality of knowledge regarding species status tends to be lower among rodents. More rodents (267 spp., or 15.8%) than non-rodents (123 spp., or 6.7%) are DD (Table 2). Similarly, unknown population trends are more common among rodents (763 spp., or 45.1%) than non-rodents (513 spp., or 27.7%) (Table 3). Rodents also tend to be at less risk overall, with 1 122 rodent species (66.3%) and 910 non-rodent species (49.2%) listed as Least Concern (LC) and 587 rodent species (34.7%) and only 385 non-rodent species (20.8%) having stable population trends (Tables 2–3).

**Table 2:**
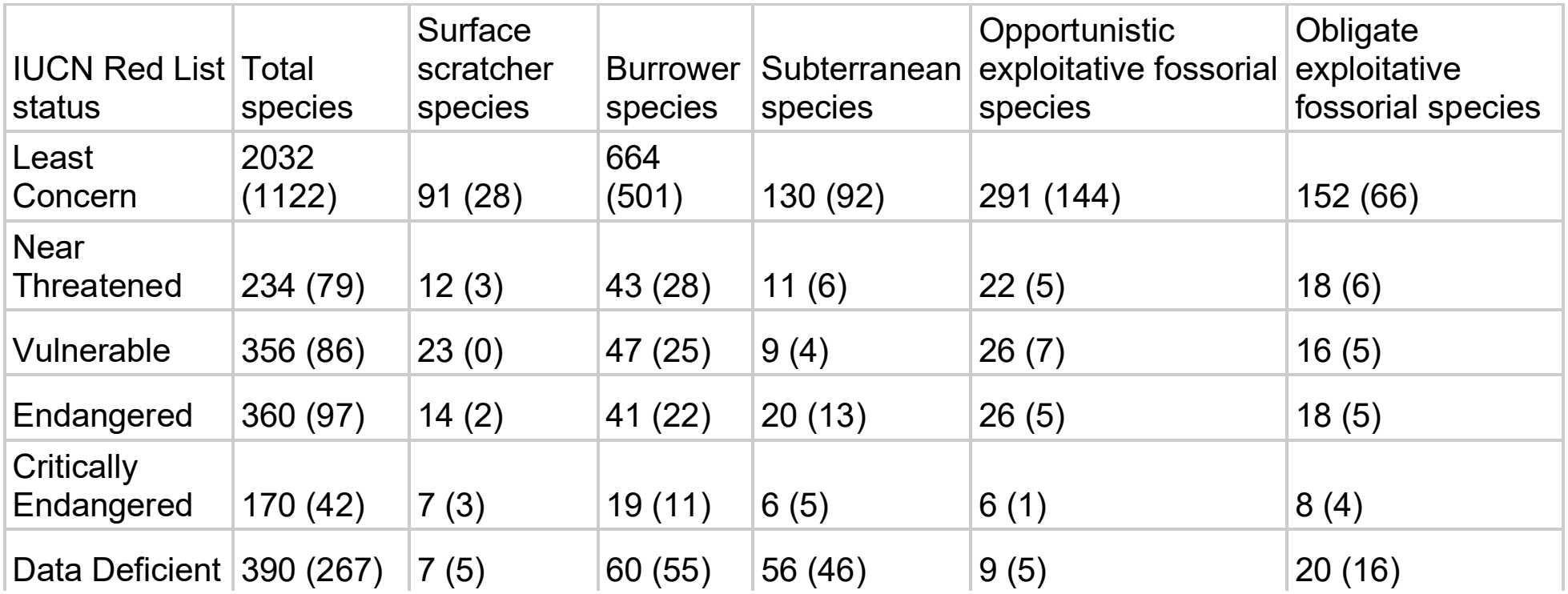
Number of species at each IUCN Red List status level across degrees of specialization for true and exploitative fossoriality, with number of rodent species in parentheses.

| IUCN Red List status | Total species | Surface scratcher species | Burrower species | Subterranean species | Opportunistic exploitative fossorial species | Obligate exploitative fossorial species |
|---|---|---|---|---|---|---|
| Least Concern | 2032 (1122) | 91 (28) | 664 (501) | 130 (92) | 291 (144) | 152 (66) |
| Near Threatened | 234 (79) | 12 (3) | 43 (28) | 11 (6) | 22 (5) | 18 (6) |
| Vulnerable | 356 (86) | 23 (0) | 47 (25) | 9 (4) | 26 (7) | 16 (5) |
| Endangered | 360 (97) | 14 (2) | 41 (22) | 20 (13) | 26 (5) | 18 (5) |
| Critically Endangered | 170 (42) | 7 (3) | 19 (11) | 6 (5) | 6 (1) | 8 (4) |
| Data Deficient | 390 (267) | 7 (5) | 60 (55) | 56 (46) | 9 (5) | 20 (16) |

**Table 3:** Number of species at each population trend status across degrees of specialization for true and exploitative fossoriality, with number of rodent species in parentheses.

| Population trend | Total species | Surface scratcher species | Burrower species | Subterranean species | Opportunistic exploitative fossorial species | Obligate exploitative fossorial species |
|---|---|---|---|---|---|---|
| Stable | 972 (587) | 53 (21) | 375 (285) | 61 (49) | 179 (96) | 70 (35) |
| Decreasing | 1295 (343) | 71 (8) | 193 (112) | 44 (34) | 105 (21) | 66 (18) |
| Unknown | 1275 (763) | 30 (12) | 306 (245) | 127 (83) | 96 (50) | 96 (49) |

390 species are classified as DD, 31.5% of which dig and 7.4% of which are exploitative fossorial (Table 2), and among the 1 275 species with unknown population trends, 36.3% dig and 15.1% exploit pre-existing underground resources (Table 3). Among LC species (2032 spp. total), 43.6% are classified as fossorial, and 21.8% are exploitative fossorial (Table 2). Smaller percentages of species listed above LC excavate soil or exploit pre-existing subterranean resources, with Critically Endangered (CR) species having the lowest prevalence of both true (18.8%) and exploitative (8.2%) fossoriality and Near Threatened (NT) species having the highest prevalences (28.2% are truly fossorial; 17.1% are exploitatively fossorial) (Table 2). Similarly, truly (50.3%) and exploitatively (25.6%) fossorial species are overrepresented among species with stable population trends and underrepresented among species with decreasing trends, of which only 23.8% dig and 13.2% are exploitative fossorial (Table 3, Fig. 2). LC listing and stable population trends are proportionally most common among burrowing and opportunistically exploitative fossorial species (i.e., those moderately specialized for each axis of subterranean habitat usage) (Fig. 2).

**Fig. 2:**
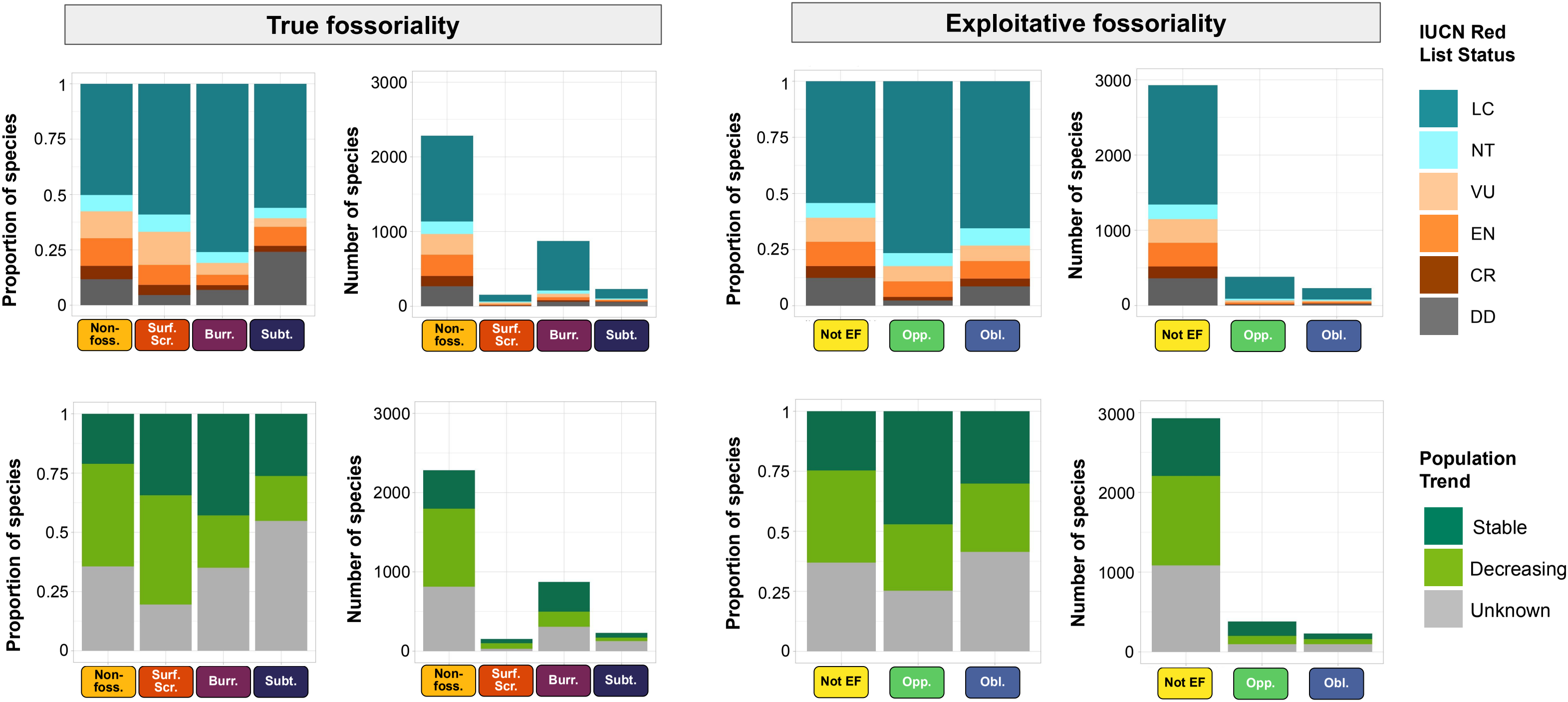
Stacked barplot of risk status across bins of specialization for true (left) and exploitative (right) fossoriality. The burrowing and opportunistic exploitative fossoriality categories have greater proportions of Least Concern listings and stable population trends, and subterranean specialists have a greater proportion of data deficiency and unknown population trends. Abbreviations: Least Concern (LC), Near Threatened (NT), Vulnerable (VU), Endangered (EN), Critically Endangered (CR), Data Deficient (DD). Alt text: Stacked barplots of risk status across bins of specialization for true and exploitative fossoriality.

### Bayesian regression fits

All model fits are good and all chains converge, as evidenced by posterior predictive checks (Supplementary Figs. 6–9), Gelman-Rubin Rhat values, and Pareto-k estimates. For all binary regressions, no species have poor Pareto-k values, and very few (0–0.3%) have moderate values (Table 4). 0–0.8% of species have poor Pareto-k values and 0.9–1.3% of species have moderate values for ordinal non-DD IUCN Red List status regressions (Table 4). The low prevalence of elevated Pareto-k values indicates good model fit and predictive power. Although comparison of conditional and marginal Bayes R^2^ for binary regressions suggests that phylogeny tends to explain a high proportion of total variance (Table 5), the predictors of interest often have strong effect sizes, indicating real impacts on proxies of knowledge quality and risk status when controlling for the effects of body size, geographic range size, and shared evolutionary history.

**Table 4:** Number of species with poor and moderate Pareto-k values for each regression.

| Response | Dataset | Number of species with Pareto-k > 0.7 | Number of species with Pareto-k between 0.55 and 0.7 |
|---|---|---|---|
| Data deficiency | All taxa | 0 | 0 |
| Data deficiency | Rodents | 0 | 0 |
| Data deficiency | Non-rodents | 0 | 1 |
| Non-DD IUCN Red List status | All taxa | 11 | 45 |
| Non-DD IUCN Red List status | Rodents | 0 | 16 |
| Non-DD IUCN Red List status | Non-rodents | 14 | 50 |
| Population trend: known vs. unknown | All taxa | 0 | 2 |
| Population trend: known vs. unknown | Rodents | 0 | 1 |
| Population trend: known vs. unknown | Non-rodents | 0 | 1 |
| Population trend: stable vs. decreasing | All taxa | 0 | 5 |
| Population trend: stable vs. decreasing | Rodents | 0 | 4 |
| Population trend: stable vs. decreasing | Non-rodents | 0 | 6 |

**Table 5:**
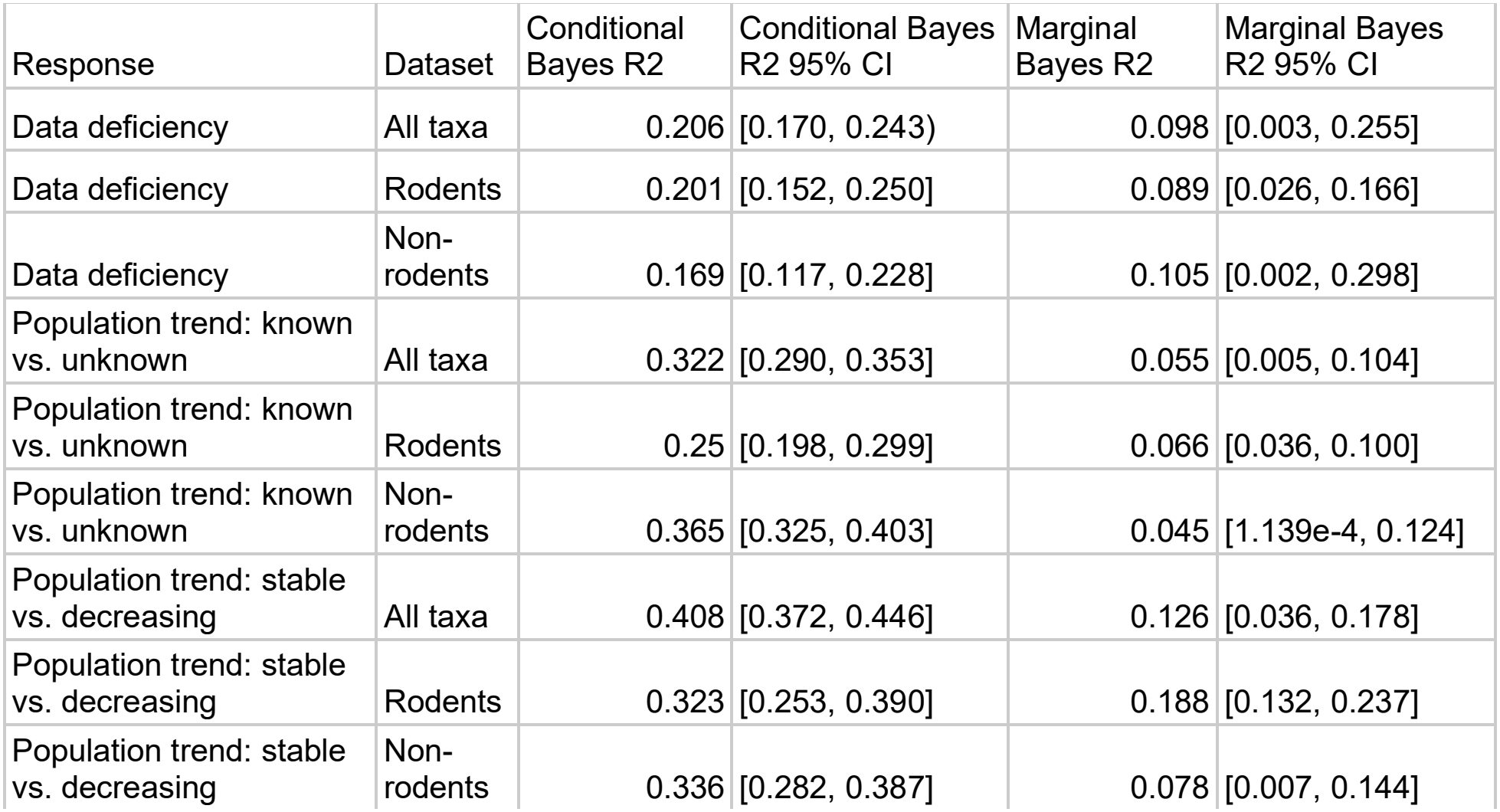
Conditional and Bayesian R^2^ with associated 95% confidence intervals for each binary regression.

### Data deficiency

In the sample containing all 3 542 species, low and moderate degrees of specialization for digging (i.e., “surface scratcher” and “burrower” categories), as well as both opportunistic and obligate exploitative fossoriality, have significant negative effects on probability of being data deficient (Fig. 3A). However, the effect of surface scratching is insignificant when only rodents or only non-rodents are examined, and both opportunistic and obligate exploitative fossoriality have significantly negative effects in the rodent sample but not the non-rodent sample (Fig. 3A–C). The only predictor to have a significant effect across all three samples is the burrowing category. Subterranean specialization has a slightly positive effect on probability of data deficiency across all samples, most notably so among non-rodents, but the associated 89% CIs include zero, indicating a weak effect (Fig. 3A–C).

**Fig. 3:**
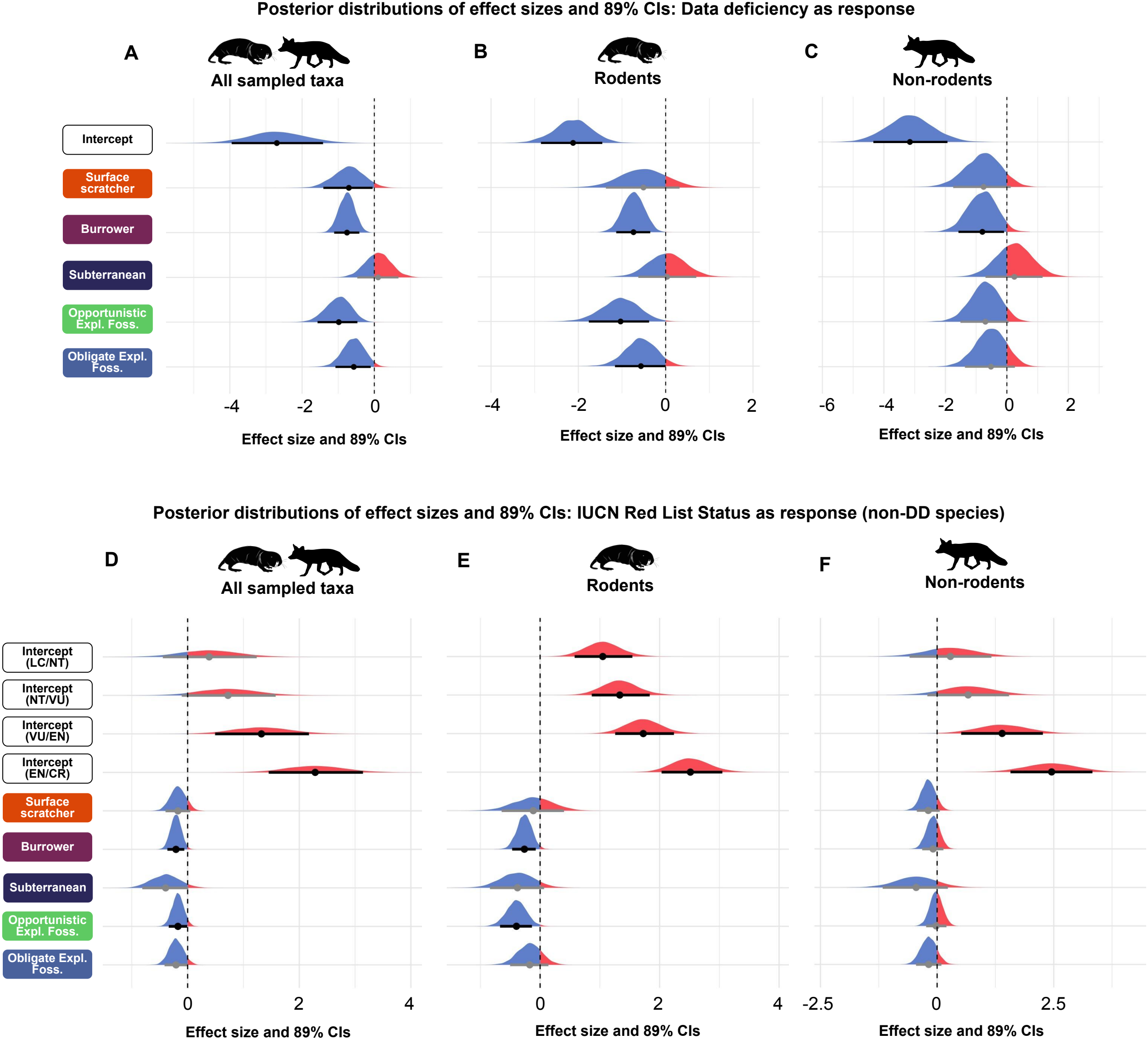
Results of regressions with data deficiency (A–C) and non-DD IUCN Red List status (D–F) as responses. Posterior distributions of conditional effects for intercepts and variables of interest for all sampled taxa (A, D), rodents (B, E), and non-rodents (C, F), with distributions (or portions thereof) above zero in red and distributions (or portions thereof) below zero in blue and significant 89% CIs represented by black bars. Alt text: Posterior distributions of predictor variables with data deficiency and non-DD IUCN Red List status as responses across the entire dataset and the rodent and non-rodent subsets.

### Non-DD IUCN Red List status

Across the entire dataset, the burrowing category and opportunistic exploitative fossoriality have significant protective effects against elevated risk (Fig. 3D). The effects of both subterranean specialization and obligate exploitative fossoriality are marginally insignificant and negative, and the effect of surface scratching is insignificant (Fig. 3D). Among rodents, only moderate degrees of specialization for digging and exploitative fossoriality have significant protective effects; the effects of all other categories are insignificant but generally negative, with surface scratching being the weakest (Fig. 3E). The effects of both true and exploitative fossoriality on extinction risk are much weaker among non-rodents, with no categories having significant effects (Fig. 3F) on IUCN Red List status. Although obligate exploitative fossoriality and all degrees of specialization for true fossoriality have slightly negative effects on extinction risk in non-rodents, opportunistic exploitative fossoriality has a negligible effect, with median slope centered around zero (Fig. 3F).

### Population trends: known vs. unknown

In the dataset containing all sampled species, surface scratching, burrowing, and opportunistic exploitative fossoriality have significant negative effects on probability of population trends being unknown, whereas subterranean specialization and obligate exploitative fossoriality have negligible effects, with the medians centered around zero (Fig. 4A). In rodents, surface scratching and burrowing have similarly significant negative effects, high degrees of specialization for both true and exploitative fossoriality have insignificant but generally negative effects, and the effect of opportunistic exploitative fossoriality is marginally insignificant (Fig. 4B). Opportunistic exploitative fossoriality is the only category with a significant negative effect among non-rodents; the effects of surface scratching and burrowing are insignificant—the former only marginally so— and generally negative, and subterranean specialization and obligate exploitative fossoriality have insignificantly positive effects (Fig. 4C).

**Fig. 4:**
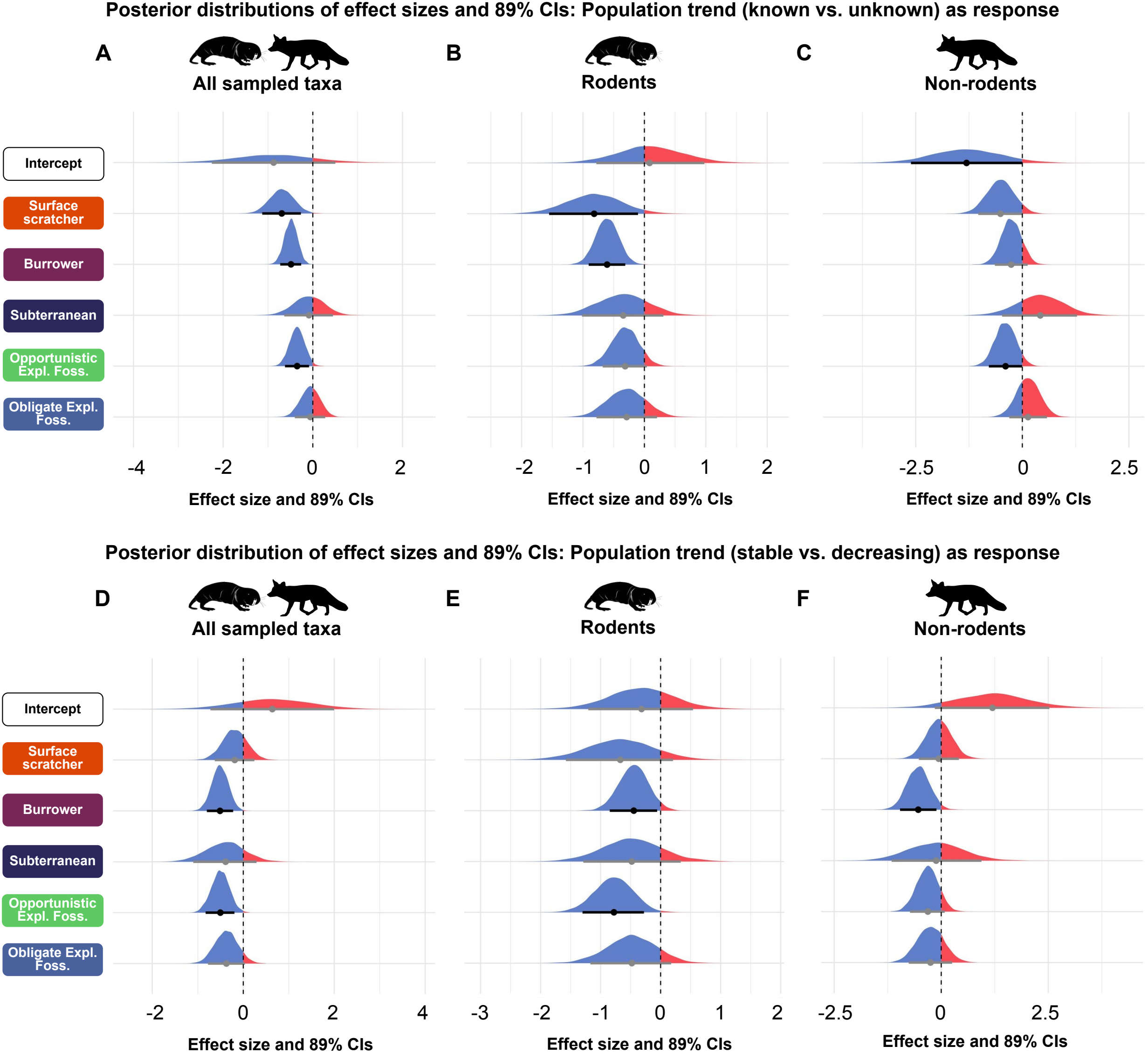
Results of regressions with known vs. unknown (A–C) and stable vs. decreasing population trend status (D–F) as responses. Posterior distributions of conditional effects for intercepts and variables of interest for all sampled taxa (A, D), rodents (B, E), and non-rodents (C, F), with distributions (or portions thereof) above zero in red and distributions (or portions thereof) below zero in blue and significant 89% CIs represented by black bars. Alt text: Posterior distributions of predictor variables with population trend as responses across the entire dataset and the rodent and non-rodent subsets.

### Population trends: stable vs. decreasing

Moderate degrees of specialization for true and exploitative fossoriality have the most strongly supported protective effects against population decline, especially in rodents. Across all sampled species, the burrowing and opportunistic exploitative fossorial categories have significantly negative effects on probability of decreasing population trends, and the effect of obligate exploitative fossoriality is generally negative but marginally insignificant (Fig. 4D). Similar patterns are observed in the rodent sample, in which only the burrowing and opportunistic exploitative fossorial categories have significant effects, both of which are negative (Fig. 4E). Among non-rodents, effects tend to be weaker, but the burrowing category has a significant negative effect (Fig. 4F). In this sample, surface scratching and subterranean specialization have negligible effects, both opportunistic and obligate exploitative fossoriality have generally negative but insignificant effects.

## Discussion

Fossorial mammals are ecosystem engineers crucial for ecosystem functioning and community recovery after natural disasters. For instance, the Mount St. Helens northern pocket gopher populations aided post-eruption succession by bioturbating soils containing plant propagules and mycorrhizal fungal spores, facilitating plant growth and accelerating community recovery (Moral and Clampitt, 1985; Yurkewycz *et al*., 2014; Maltz *et al*., 2024). Unfortunately, many fossorial mammal species are threatened, endangered, or recently extinct, particularly in regions such as Australia, where digging mammal declines are negatively affecting ecosystem health and function (Fleming *et al*., 2013; Prendergast, 2015; Beca *et al*., 2021; Baynes-Rock, 2026). Digging mammals are crucial in a rapidly changing world. Their extinction could jeopardize entire ecosystems and prevent adequate and timely recovery from increasingly intense and frequent wildfires, droughts, or other impacts of anthropogenic climate change. Understanding the relationship between fossorial ecologies and extinction susceptibility is key to better identifying at-risk groups, conserving ecosystem engineers and keystone species, and predicting and mitigating future biodiversity loss. Additionally, although many mammals rely upon access to other species’ burrows and similar resources, the effects of such understudied, fossorial-adjacent behaviours on extinction risk are largely unknown.

I explored broad-scale relationships between degree of specialization for multiple axes of subterranean habitat usage (i.e., excavating substrate and utilizing pre-existing underground resources) and extinction risk across extant terrestrial mammals and investigated whether extreme specialization drives elevated risk when controlling for body size, geographic range size, and phylogeny. My results suggest that accessing subterranean habitats through burrowing or exploitation of pre-existing underground resources is more beneficial than excavating topsoil. Moderate degrees of specialization for both examined axes of underground habitat usage best protect against elevated extinction risk, especially in rodents. I also assessed whether increased utilization of the subterranean habitat, which has been posited as a possible driver of lower quality of risk status knowledge in some mammal groups (Stephenson, 2017; Parallés *et al*., 2025; Li *et al*., 2026), has a significant effect on data deficiency and probability of population trends being unknown. Interestingly, low to moderate degrees of specialization for digging and exploitative fossoriality tend to be associated with lower probability of data deficiency and unknown population trends, but subterranean and obligate exploitative fossorial specialization do not significantly correlate with lack of knowledge regarding risk status. The non-linearity and clade specificity of my results indicate that retaining ecological and phylogenetic nuance is crucial for attaining a deep understanding of the ecology-extinction risk relationship.

IUCN Red List status and population trends are ubiquitous and valuable metrics of extinction susceptibility, yet nuance is needed when using these metrics as proxies for extinction susceptibility. No other metrics of risk are available for and applicable to as many species as Red List status or IUCN-documented population trends, and usage of different metrics would drastically limit sample size and introduce issues of comparison (e.g., body size-related population ceiling levels). Population decline and low total population counts are considered primary indicators for mammalian endangerment by the IUCN (Edgar, 2025), although Red List status can be assigned based solely on background information on habitat loss or similar factors (*Guidelines for application of IUCN Red List criteria at regional and national levels: version 4.0*). Issues of scale are prevalent and dependent on location and resource availability: utilizing a finer geographic scale will result in more areas where a given taxon is unrecorded, whereas mapping at a coarser scale will have the opposite effect (*Guidelines for application of IUCN Red List criteria at regional and national levels: version 4.0*). Red List status may thus be influenced by geographic, economic, and sociopolitical factors independent of intrinsic species traits or extrinsic threats. Furthermore, species that have the same Red List status or population trend may be under disparate levels of scrutiny and/or at drastically different risk. For instance, the eastern gray squirrel (*Sciurus carolinensis*) is listed as “Increasing” because it thrives in urban habitats and likely numbers in the millions, although exact population levels are difficult to determine. By contrast, the scimitar-horned oryx (*Oryx dammah*) is listed as “Increasing” because recent reintroduction and breeding efforts have begun to reverse steep population declines and local extirpations, but fewer than 200 wild individuals remain. In this study, both species’ population trends were considered “Stable,” but one is clearly at greater risk, and these differences are reflected in IUCN Red List status (LC and EN). Conversely, the wolverine (*Gulo gulo*) is listed as LC but has a “Decreasing” population trend, reflecting its depleted population levels in many regions despite its low risk of immediate extinction, a stark contrast to the situation of *S. carolinensis*. The consistency of my results across response variables (i.e., IUCN Red List status and population trend) therefore indicates real, strongly supported patterns.

Regardless of whether non-DD IUCN Red List status or population trend (i.e., stable vs. decreasing) is used as a risk proxy, all degrees of specialization for true and exploitative fossoriality have negligible to significantly protective effects against elevated risk; none constitute risk factors. This pattern highlights the benefits of underground habitat usage, including access to novel food sources (e.g., roots, tubers, soil invertebrates, other soil-dwelling mammals) and shelter for resting, rearing young, and evading predators and natural disasters (Nevo, 1979; Andersen, 1982; Liow *et al*., 2008; Davidson *et al*., 2009; Pinkert *et al*., 2025). However, the relationships between specialization for subterranean habitat use and extinction risk are largely non-linear and clade-specific. For true fossoriality, surface scratching has insignificant effects on risk, whereas the burrowing category is significantly protected across the entire sample and within Rodentia, as well as in non-rodents when population trend is used as a risk proxy (Figs. 3–4). These results suggest that the advantages of excavating topsoil and/or using shallow depressions, forms, or scrapes are marginal compared to those conferred by excavating or modifying burrows. Surface scratchers may be able to obtain some of the same food items as more specialized fossors (e.g., accessing hypogeal fungi or soil invertebrates via foraging holes) and somewhat resist predation compared to non-fossorial species (e.g., by sheltering in a form), but an inability to fully utilize the subterranean habitat may increase their risk compared to burrowing taxa, particularly during natural disasters and similar environmental stresses. Furthermore, surface scratchers experience greater offspring vulnerability to aboveground predation than burrowers, which often leads to investment in fewer precocial offspring (Yamada *et al*., 1988; Wolff and Peterson, 1998; Künkele *et al*., 2005; Sibly and Brown, 2007; Sibly and Brown, 2009), a strategy that can elevate extinction risk if juvenile mortality is not minimized (Smith, 2024). As such, burrowers may be uniquely able to resist human-driven challenges, such as more frequent natural disasters and increased predation and competition from invasive species, at least at broad taxonomic and geographic scales. Similarly, opportunistic exploitative fossoriality consistently constitutes a significant protective effect across all sampled mammals and rodents (Figs. 3–4), likely reflecting the relatively small costs of utilizing existing underground spaces, especially on an as-needed basis or in conjunction with other kinds of resources (e.g., tree holes, thickets, hollow logs). Opportunistic exploitative fossoriality may not require the same level of morphological, physiological, or behavioural adaptation as habitual digging or even obligate exploitative fossoriality, allowing such species to reap the benefits of the subterranean habitat without experiencing costs (e.g., limited dispersal ability, energetic costs of excavation, altered sensory physiology that increases aboveground predation risk).

Notably, extreme specialization for either axis of subterranean habitat usage does not confer significant risk nor protection, although these effects can be marginally insignificant when all sampled species are considered. The effects of subterranean and obligate exploitative fossorial specialization are marginally insignificant when non-DD IUCN Red List status is used as a risk proxy (Fig. 3D); similarly, obligate exploitative fossoriality has a marginally insignificant effect when known population trend is the response (Fig. 4D), possibly reflecting minimization of aboveground predation and similar benefits of maximizing subterranean habitat usage. However, these effects are less strongly supported when rodents and non-rodents are examined separately (Fig. 3E–F, Fig. 4E–F), corroborating their apparently weak impact. The costs of purely subterranean life may temper the benefits at broad taxonomic and geographic scales, but perhaps not enough to facilitate the elevated risk level that is often expected and/or observed for ecological specialists (Brown, 1984; Safi and Kerth, 2004; Munday, 2004; Wilson *et al*., 2007; Gómez Cano *et al*., 2013; Pratchett *et al*., 2016). Alternatively, the tendency of more specialized fossors to be small-bodied (Nevo, 1979; Lacey, 2000; Rosario Carotenuto *et al*., 2020) and the arguably lower extinction risk among smaller mammal species (Cardillo, 2003; Cardillo, 2005; Davidson *et al*., 2009; Fritz *et al*., 2009; Isaac, 2009; Chichorro *et al*., 2019) may obscure the true effects of subterranean specialization on extinction susceptibility.

Broader-scale processes, including those not driven by human activity, may also place some specialized species at higher risk than currently documented by the IUCN. Because background extinction susceptibility at macroevolutionary scales does not always correlate with present-day risk patterns (Smits, 2015), the relationship between extinction risk at the scale captured by the IUCN and at broader macroevolutionary levels remains enigmatic. For example, the southern marsupial mole (*Notoryctes typhlops*) is listed as LC, but a recent study found genomic evidence for a steep population decline over the late Pleistocene and Holocene, indicating greater risk (Frankenberg *et al*., 2025). Furthermore, it is unclear whether subterranean specialization constitutes a fatal attractor or macroevolutionary ratchet (Van Valkenburgh *et al*., 2004; Van Valkenburgh *et al*., 2018; Jablonski and Edie, 2025) in mammals. If so, subterranean taxa may be at greater risk on macroevolutionary scales. Additionally, although some obligate exploitative fossorial species can use multiple types of pre-existing subterranean resources (e.g., *Elephantulus intufi*, which can shelter in various kinds of rocky crevices or small rodent burrows (*Handbook of the Mammals of the World*, Vol. 8, p. 217)), many such species (e.g., black-footed ferret) depend on access to pre-existing burrows—sometimes produced by a single species or clade—which suggests a more precarious position than might be currently appreciated, underscoring the need for conservation of fossorial ecosystem engineers.

Perhaps surprisingly given the elusive lifestyle of species more specialized for the underground habitat, which can pose difficulties for capture and study, neither subterranean nor obligate exploitative fossorial specialization have significant effects on degree of knowledge regarding species risk status. Subterranean digging specialization does constitute a slight risk factor for data deficiency and unknown population trends, especially in non-rodents, but these patterns are insignificant when controlling for body size and range area. Sample size limitations precluded analysis of interactions between specialization for the subterranean habitat, body size, and geographic range area in this study, but these relationships merit future inquiry. Low to moderate degrees of specialization for subterranean habitat usage consistently have significant negative effects on the probability of data deficiency and unknown population trend status, especially among rodents, suggesting that some digging capability and opportunistic usage of pre-existing underground resources actually correlate with greater quality of risk status knowledge. This phenomenon may be due, at least in part, to geographic factors (e.g., burrowing species are more common in the Global North and highly colonized regions such as Australia (Pinkert *et al*., 2025)) or relatively frequent comparative study of digging mammals and their habits (e.g., Kinlaw, 1999; Davidson *et al*., 2012; Sansalone *et al*., 2020).

The slightly elevated risk of data deficiency and unknown population trend status among subterranean specialists, particularly among non-rodents, may call into question whether the results observed in the data-rich samples may be partly artefacts of sampling. The IUCN prefers precautionary (i.e., classifying a species as threatened barring evidence indicating otherwise) over evidentiary attitudes (i.e., classifying a species as non-threatened barring evidence indicating substantial threats), requires extensive justification for DD listings, and recommends treating DD species as automatically threatened (*Guidelines for application of IUCN Red List criteria at regional and national levels: version 4.0*). If we assume all DD species are threatened, results remain very similar to those in Fig. 3D–F, in which subterranean specialization is marginally protective and obligate exploitative fossoriality has a significant negative effect across the dataset as a whole but not within individual rodent and non-rodent samples (Supplementary Fig. 11). This similarity suggests that the results of this study are robust to sampling biases.

Strong phylogenetic signal in the regressions (Table 5) is consistent with rodents driving some overall results, and rodents and non-rodents often exhibit different patterns, indicating the importance of determining whether apparently mammal-wide patterns are rodent-driven. Rodents are more poorly documented on average—which makes the effects of true and exploitative fossoriality on their probability of data deficiency and unknown population trend status even more striking—and less at risk overall (Tables 2–3). High prevalence of digging behaviour among rodents may at least partly explain their lower risk, as well as why results from the whole dataset often more closely resemble those from the rodent sample. Rodents have a more stereotyped *bauplan* and span fewer body size bins than terrestrial non-rodents as a whole, which also might explain their higher frequency of digging species and the fact that digging tends to be more protective against elevated risk and population decline in this group. Climate change, erosion, and anthropogenic habitat destruction are drastically changing the resource landscape, and species with fewer ecological and functional constraints may be less susceptible to extinction. Rodents’ ever-growing incisors provide an additional digging tool and might release constraints on digging mode that other clades experience (e.g., carnivorans only scratch-dig and talpids exclusively use humeral-rotation, but many rodents can head-lift, scratch, and/or chisel-tooth dig). Such digging mode flexibility may expand niche breadth and mitigate risk; for instance, within *Thomomys*, chisel-tooth digging species can inhabit harder soils and harsher environments than primarily scratch-digging species (Marcy *et al*., 2013).

Among non-rodents, accessing the subterranean habitat may have more unclear effects on risk because of range limitations, uneven environmental shifts across regions, and the inability of fossoriality to buffer against all impacts of climate change. Rodents are ubiquitous, and numerous successful families (e.g., Sciuridae, Muridae) occupy multiple continents, whereas many non-rodent clades are limited to a single region or landmass. For instance, chrysochlorids are endemic to sub-Saharan Africa, all but one xenarthran species occupy Central or South America, and most non-didelphid marsupials are limited to Oceania. Although fossoriality buffers against many effects of climate change, including wildfires and minor temperature shifts, it provides little protection against others, such as floods. Especially in regions experiencing elevated intensity of environmental changes affecting species that access the underground habitat (e.g., Australia, Amazon rainforest) (Fleming *et al*., 2013; Jiménez-Nuñoz *et al*., 2016), wide-ranging rodent groups may appear to be better protected than endemic non-rodent groups, particularly if patterns are examined at higher taxonomic levels. Hierarchical effects may be at play because although most clades have interspecific variation in ecology and geographic limitations, wider-ranging groups likely have limited-range species in different kinds of environments, buffering against entire-clade extinction if environmental changes affect certain regions more strongly than others. Investigation of biogeographic impacts on the clade-ecology-extinction risk relationship is needed.

Examining the impacts of subterranean habitat usage on extinction risk and lineage fate in deep time may provide critical context for the disparity in species’ responses to the current biodiversity crisis. True and exploitative fossoriality have a rich history in the synapsid fossil record. Many Permo-Triassic dicynodont and cynodont taxa, as well as Mesozoic mammaliaformes and numerous Cenozoic mammals, have been found in burrows of their own making or are interpreted as fossorial based on morphology (e.g., Cox, 1972; Martin and Bennett, 1977; Rose and Emry, 1983; Smith, 1987; Damiani *et al*., 2003; Luo and Wible, 2005; Angielczyk *et al*., 2019; Panciroli *et al*., 2021; Francischini *et al*., 2023; Abbott *et al*., 2025). Although exploitative fossoriality is more difficult to prove, likely cases exist. A burrow constructed by and containing a cynodont was exploited by an amphibian (Fernandez *et al*., 2013), and a small therocephalian may have used a partially infilled dicynodont burrow (Smith *et al*., 2021). Early mustelids (e.g., *Zodiolestes*) utilized rodent burrows (Martin and Bennett, 1977; Hunt *et al*., 2019), possibly paralleling black-footed ferrets’ exploitation of prairie dog burrows. The correlation between exploitative fossoriality and risk in fossil taxa remains largely unexplored and merits future study.

Elevated vertebrate burrowing frequency during periods of massive environmental change (e.g., Permo-Triassic Mass Extinction, Cisuralian aridification event) indicate that true fossoriality has been a survival tool since the Paleozoic (Marchetti *et al*., 2024). However, the effects of digging specialization on extinction susceptibility in fossil lineages may have been as complex as they are in extant taxa. Within Dicynodontia, low to moderate degrees of fossorial specialization may have reduced risk; *Lystrosaurus*, a generalized dicynodont capable of burrowing, is a remarkable Permo-Triassic “disaster taxon” (Botha and Smith, 2007), and the moderately specialized fossor *Diictodon* survived the end-Guadalupian extinction and enjoyed the longest dicynodont stratigraphic range (King, 1993). The highly specialized cistecephalids were short-lived and endemic (Fröbisch, 2008; Angielczyk *et al*., 2019), thereby mirroring the repeated turnover of Cenozoic subterranean rodent clades possibly driven by reliance on specific habitat qualities (Calede *et al*., 2011; Samuels and Hopkins, 2017). In these cases, extreme specialization appears detrimental to survivorship, seemingly at odds with the results of this study. However, because the modern biota represents a mere snapshot of all life and is anthropogenically influenced, patterns in extant taxa may not be representative of broader trends across time, space, and phylogeny, many of which remain unexplored. More study on the stability of the fossoriality-extinction risk relationship across temporal and evolutionary scales is needed. Additionally, extant mammalian diversity often fails to capture ecological heterogeneity across a lineage’s evolutionary history, which should be relevant in estimating a clade’s long-term extinction susceptibility. For example, both extant beaver species are semiaquatic, but most fossil castorid taxa are highly specialized burrowers (Martin and Bennett, 1977; Hugueney and Escuillié, 1996). Including fossil taxa in future analyses will provide better evolutionary context for present-day patterns and illuminate changes in the fossoriality-extinction relationship over time. Examining extinction susceptibility among fossorial mammals during past periods of environmental upheaval that mirror current climate change patterns, such as the Paleocene-Eocene Thermal Maximum or Pliocene warming, may help us better predict and mitigate future biodiversity loss among ecologically crucial modern taxa.

## Conclusion

Accessing subterranean habitats by way of digging and/or exploiting pre-existing underground resources can confer benefits that may help buffer against extinction in a rapidly changing world, but specialization as a potential mediator of this axis of the ecology-extinction risk relationship has historically been overlooked. Using multiple IUCN-derived extinction risk proxies, novel trait data for 3 542 extant terrestrial mammal species, and Bayesian hierarchical models, I demonstrate that no degree of specialization for true and exploitative fossoriality is associated with elevated risk, and that moderate specialization best protects against extinction. Moderately specialized species may be able to reap the benefits of subterranean habitat access without committing to extreme morphological or physiological adaptations, which can have substantial drawbacks (e.g., limited dispersal ability). Extreme specialization has less clear impacts on extinction susceptibility. Additionally, results can differ when all sampled species, only rodents, or only non-rodents are considered. These findings highlight the importance of quantifying axes of ecology and behaviour in a nuanced manner and accounting for external factors such as shared evolutionary history when exploring the relationship between species lifestyle and extinction risk.

## Acknowledgements

Many thanks to Kenneth Angielczyk, Mark Webster, Graham Slater, Zhe-Xi Luo, Callum Ross, and the Angielczyk lab for their helpful feedback on the contents of this manuscript. I am grateful to Anderson Feijó, Lauren Johnson, and Adam Ferguson for access to the Field Museum of Natural History Mammalogy Library.

## Funding

This work did not receive any specific funding.

## Conflict of interest

The author has no conflicts of interest to declare.

## Data availability

All data and code are available at https://figshare.com/s/592a789d33f79962dccc (DOI: 10.6084/m9.figshare.33372739).

## Notes

https://figshare.com/s/592a789d33f79962dccc

### Competing Interest Statement

The authors have declared no competing interest.

