## Supplement for "Complex relationships between subterranean habitat usage and extinction risk in mammals"

<u>Full list of keywords for true fossoriality:</u> dig[ging], burrow[ing], tunnel[ing], self-dug, fossorial, excavating or excavation (i.e., of earthbound substrate such as soil), under the surface/ground/soil (i.e., in a self-dug space), (self-dug) hibernaculum/hibernacula, semifossorial, subterranean (in the context of self-dug or modified underground shelter), bury[ing] (especially in the context of building subterranean food caches), churn[ing] of soil/substrate, scrape/depression/form (i.e., in the context of self-dug shelter on the surface), den[ning] (in the context of excavating subterranean nests), sett[s], feeding hole[s], hip-hole[s] (i.e., the shallow shelter some kangaroo species excavate), horn[ing] the ground (in the context of artiodactyls excavating shallow ruts in the soil).

<u>Full list of keywords for exploitative fossoriality:</u> us[ing]/steal[ing]/tak[ing] or taken/tak[ing] advantage of/shelter[ing] in/tak[ing] refuge in/nest[ing] in/build[ing] nest[s] in/modify[ing]/adapt[ing]/hunt[ing] in/pursu[ing]/find[in] prey in/enter[ing] (pre-)existing burrow[s], other species’ burrow[s] (e.g., “rodent burrows”, “porcupine burrows”, “badger setts”, “fox dens”), abandoned burrow[s], rock[y] crevice[s], (other earthbound/subterranean) crevice[s], space[s] between/under/among[st] boulders/rocks, cave[s], hole[s] in the ground, crack[s] (i.e., in rocky substrate or soil), (terrestrial/subterranean) termite mounds or termitaria, under the surface (i.e., in a non-self-dug shelter), (non-self-dug) hibernaculum/hibernacula, natural [earthbound/subterranean] cavit[ies].

### Supplementary Figure Captions

Fig. 1: Intercept-only prior predictive checks for regressions with data deficiency as the response for the entire sample (3 542 spp.), the rodent sample (1 693 spp.), and the non-rodent sample (1 849 spp.). Chosen priors include: normal(-2, 1) for the entire sample, normal(-1.75, 1) for the rodent sample, and normal(-2.5, 1) for the non-rodent sample. $y$ represents the observed distribution of response categories across each sample, and $y_{rep}$ represents the replicated data (500 draws) using the intercept priors.

Alt text: Intercept prior predictive checks for regressions with data deficiency as the response.

Fig. 2: Intercept-only prior predictive checks for regressions with non-Data Deficient IUCN Red List status as the response for the entire sample (3 152 spp.), the rodent sample (1 426 spp.), and the non-rodent sample (1 726 spp.). Chosen priors include: normal(-2, 1) for the entire sample, normal(-1.75, 1) for the rodent sample, and normal(-2.5, 1) for the non-rodent sample. $y$ represents the observed distribution of response categories across each sample, and $y_{rep}$ represents the replicated data(500 draws) using the intercept priors. Abbreviations: Least Concern (LC), Near Threatened (NT), Vulnerable (VU), Endangered (EN), Critically Endangered (CR).

Alt text: Intercept prior predictive checks for regressions with non-Data Deficient IUCN Red List status as the response.

Fig. 3: Intercept-only prior predictive checks for regressions with known vs. unknown population trend as the response for the entire sample (3 542 spp.), the rodent sample (1 693 spp.), and the non-rodent sample (1 849 spp.). Chosen priors include: normal(-0.55, 1) for the entire sample, normal(-0.2, 1) for the rodent sample, and normal(-1, 1) for the non-rodent sample. $y$ represents the observed distribution of response categories across each sample, and $y_{rep}$ represents the replicated data (500 draws) using the intercept priors.

Alt text: Intercept prior predictive checks for regressions with known vs. unknown population trend status as the response.

Fig. 4: Intercept-only prior predictive checks for regressions with stable vs. decreasing population trend as the response for the entire sample (2 267 spp.), the rodent sample (930 spp.), and the non-rodent sample (1 337 spp.). Chosen priors include: normal(1.5, 1.25) for the entire sample, normal(2, 1.25) for the rodent sample, and normal(1.25, 1.25) for the non-rodent sample. $y$ represents the observed distribution of response categories across each sample, and $y_{rep}$ represents the replicated data (500 draws) using the intercept priors.

Alt text: Intercept prior predictive checks for regressions with stable vs. decreasing population trend status as the response.

Fig. 5: Intercept-only prior predictive checks for regressions with non-threatened vs. threatened IUCN Red List status (Data Deficient species treated as threatened) as the response for the entire sample (3 542 spp.), the rodent sample (1 693 spp.), and the non-rodent sample (1 849 spp.).

Chosen priors include: normal(-0.6, 1) for the entire sample, normal(-0.9, 1) for the rodent sample, and normal(-0.2, 1) for the non-rodent sample. $y$ represents the observed distribution of response categories across each sample, and $y_{rep}$ represents the replicated data (500 draws) using the intercept priors.

Alt text: Intercept prior predictive checks for regressions with non-threatened vs. threatened (including Data Deficient) IUCN Red List status as the response.

Fig. 6: Posterior predictive checks using 500 randomly sampled posterior draws for each model with data deficiency as the response. Clockwise from top left: all sampled taxa, rodents, non-rodents. $y$ represents the known distribution of ranks for each digging mode, and *y*rep is the replicated data.

Alt text: Posterior predictive check showing good model fit for regressions with data deficiency as the response.

Fig. 7: Posterior predictive checks using 500 randomly sampled posterior draws for each model with non-Data Deficient IUCN Red List status as the response. Clockwise from top left: all sampled taxa, rodents, non-rodents. $y$ represents the known distribution of ranks for each digging mode, and *y*rep is the replicated data. Abbreviations: Least Concern (LC), Near Threatened (NT), Vulnerable (VU), Endangered (EN), Critically Endangered (CR).

Alt text: Posterior predictive check showing good model fit for regressions with non-Data Deficient IUCN Red List status as the response.

Fig. 8: Posterior predictive checks using 500 randomly sampled posterior draws for each model with known vs. unknown population trend status as the response. Clockwise from top left: all sampled taxa, rodents, non-rodents. *y* represents the known distribution of ranks for each digging mode, and *y*rep is the replicated data.

Alt text: Posterior predictive check showing good model fit for regressions with known vs. unknown population trend status as the response.

Fig. 9: Posterior predictive checks using 500 randomly sampled posterior draws for each model with stable vs. decreasing population trend status as the response. Clockwise from top left: all sampled taxa, rodents, non-rodents. *y* represents the known distribution of ranks for each digging mode, and *y*rep is the replicated data.

Alt text: Posterior predictive check showing good model fit for regressions with stable vs. decreasing population trend status as the response.

Fig. 10: Posterior predictive checks using 500 randomly sampled posterior draws for each model with non-threatened (i.e., Least Concern or Near Threatened) vs. threatened (VU and above; DD) status as the response. Clockwise from top left: all sampled taxa, rodents, non-rodents. *y* represents the known distribution of ranks for each digging mode, and *y*rep is the replicated data.

Alt text: Posterior predictive check showing good model fit for regressions with non-threatened vs. threatened (including Data Deficient) IUCN Red List status as the response.

Fig. 11: Results of regressions with threatened (including DD) vs. non-threatened status as the response. Posterior distributions of conditional effects for intercepts and variables of interest for all sampled taxa (A), rodents (B, and non-rodents (C), with distributions (or portions thereof) above zero in red and distributions (or portions thereof) below zero in blue and significant 89% CIs represented by black bars.
