## Supplementary figures and images for "Complex relationships between subterranean habitat usage and extinction risk in mammals"

### Supplementary Figs. 1-4

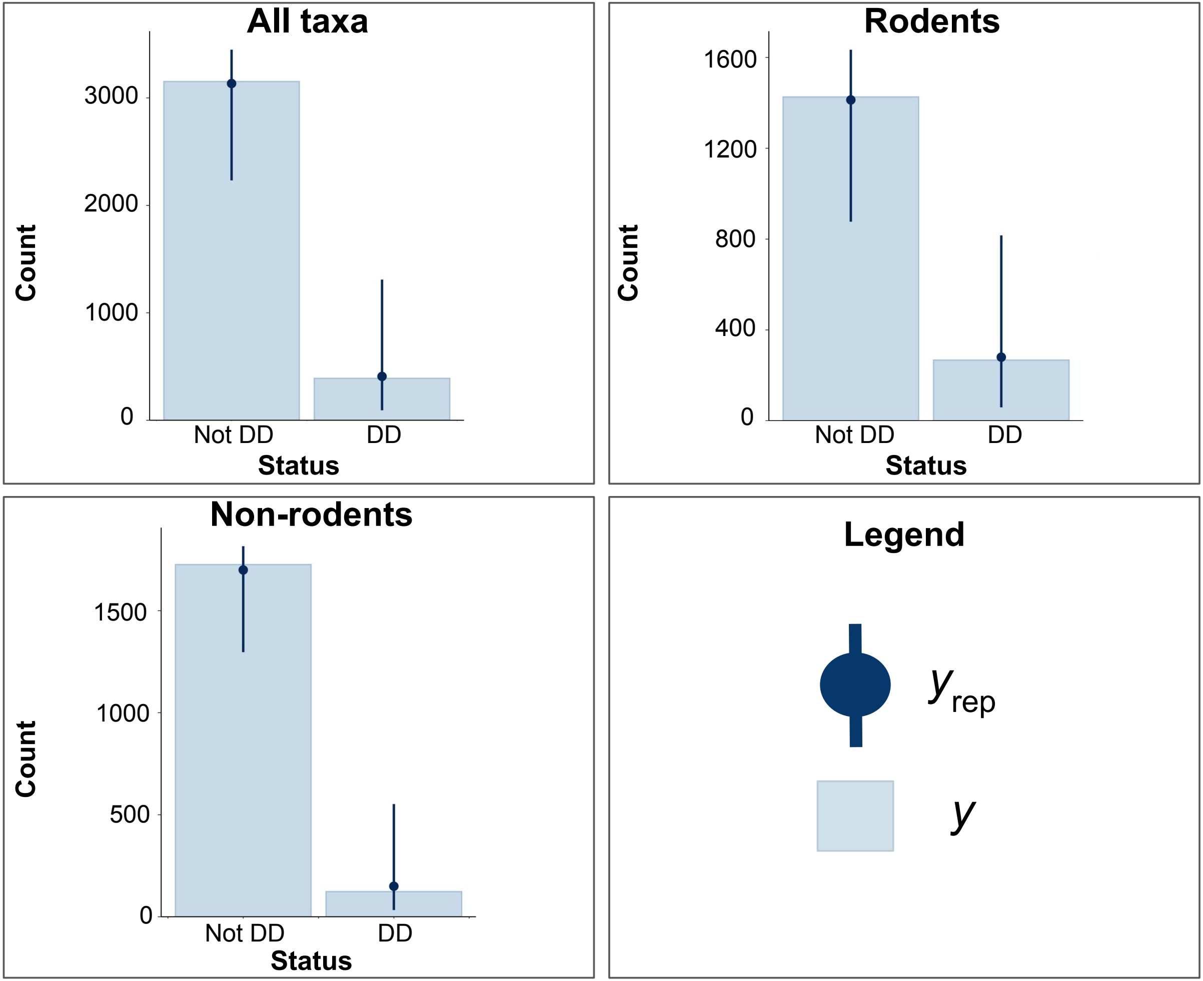

All taxa
Count
3000
2000
1000
0
Not DD
DD
Status
Rodents
Count
1600
1200
800
400
0
Not DD
DD
Status
Non-rodents
Count
1500
1000
500
0
Not DD
DD
Status
Legend
$y_{rep}$
$y$

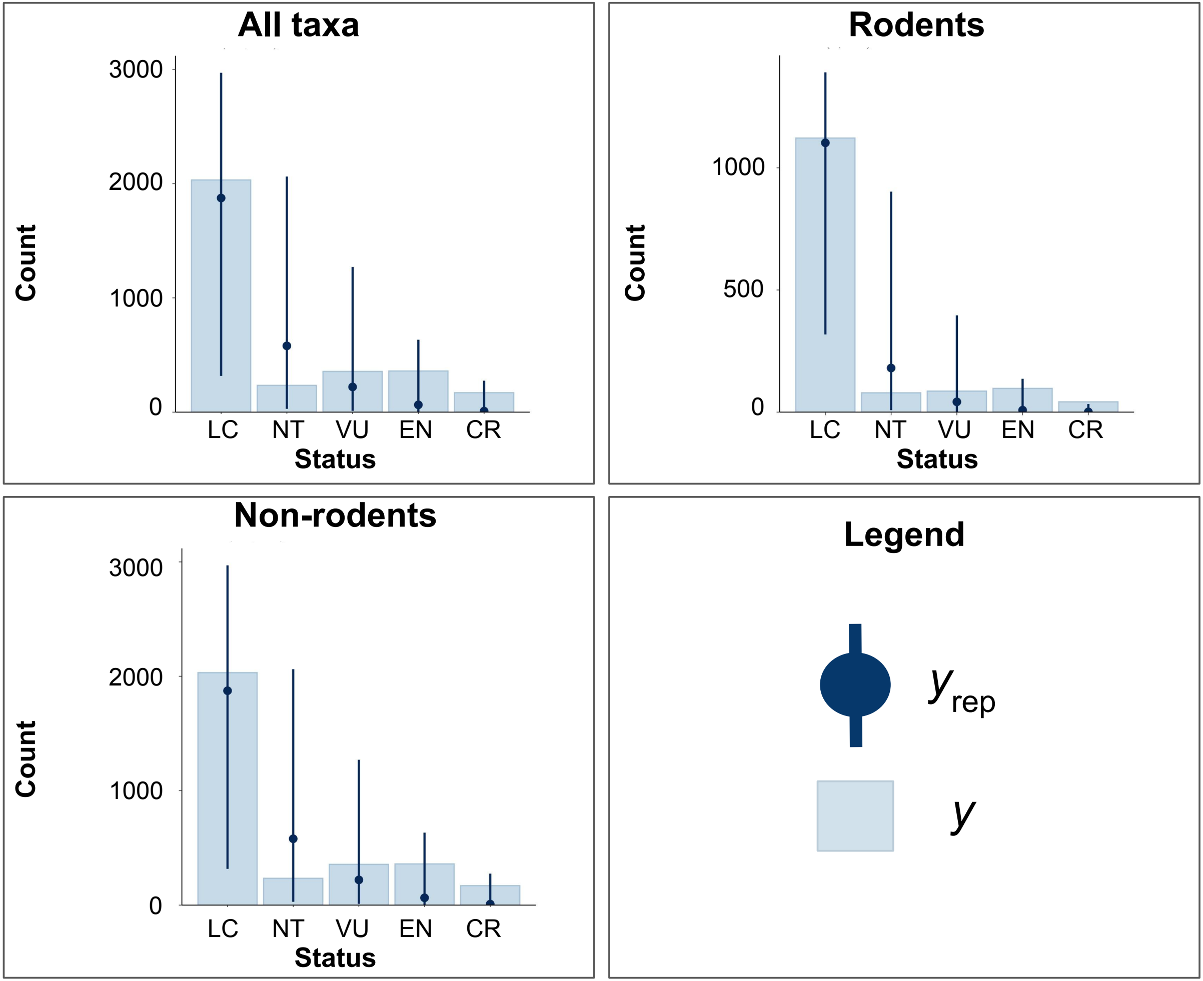

All taxa
Count
3000
2000
1000
0
LC
NT
VU
EN
CR
Status
Rodents
Count
1000
500
0
LC
NT
VU
EN
CR
Status
Non-rodents
Count
3000
2000
1000
0
LC
NT
VU
EN
CR
Status
Legend
$y_{\text{rep}}$
$y$

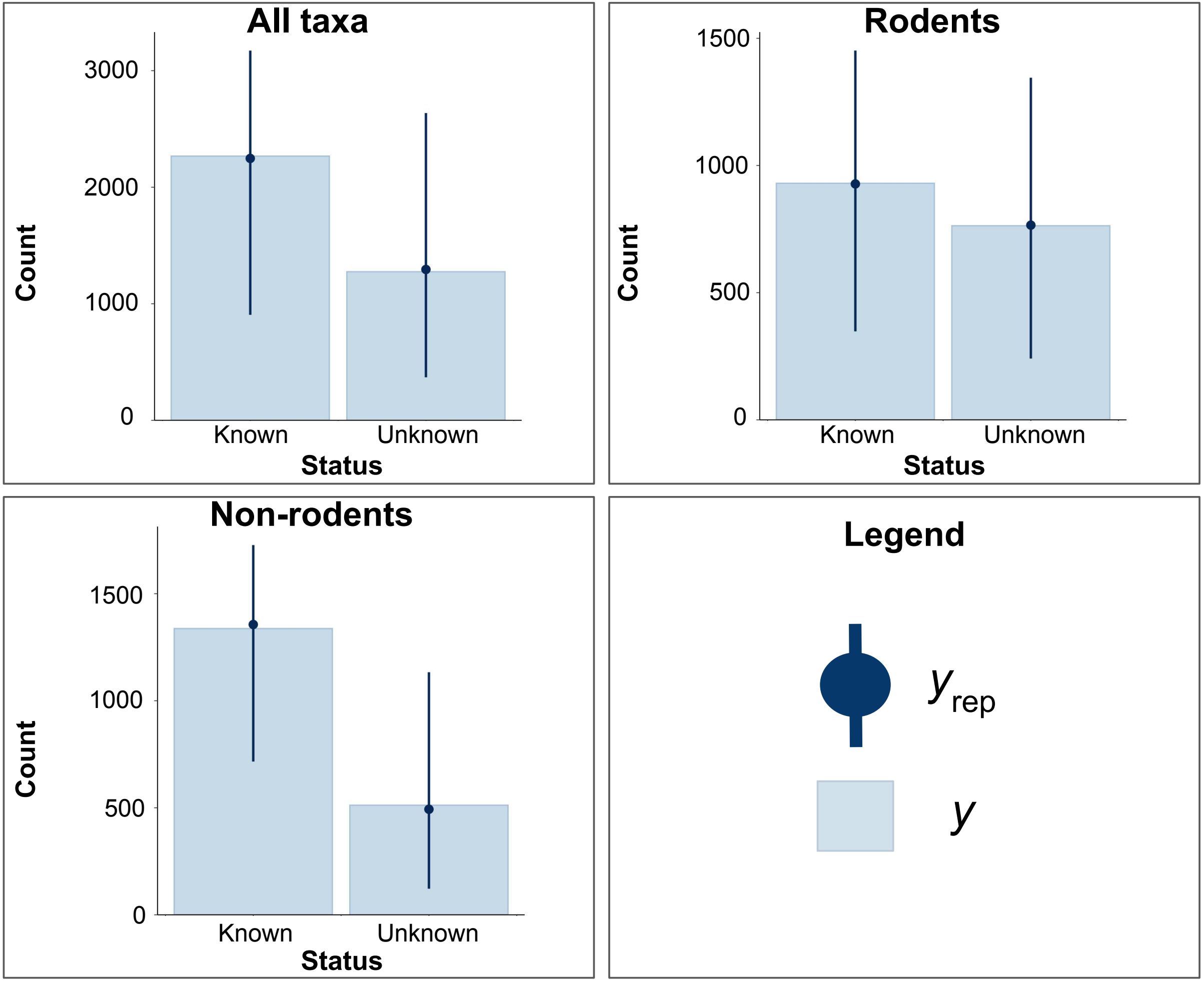

All taxa
Count
3000
2000
1000
0
Known
Unknown
Status
Rodents
Count
1500
1000
500
0
Known
Unknown
Status
Non-rodents
Count
1500
1000
500
0
Known
Unknown
Status
Legend
$y_{\text{rep}}$
$y$

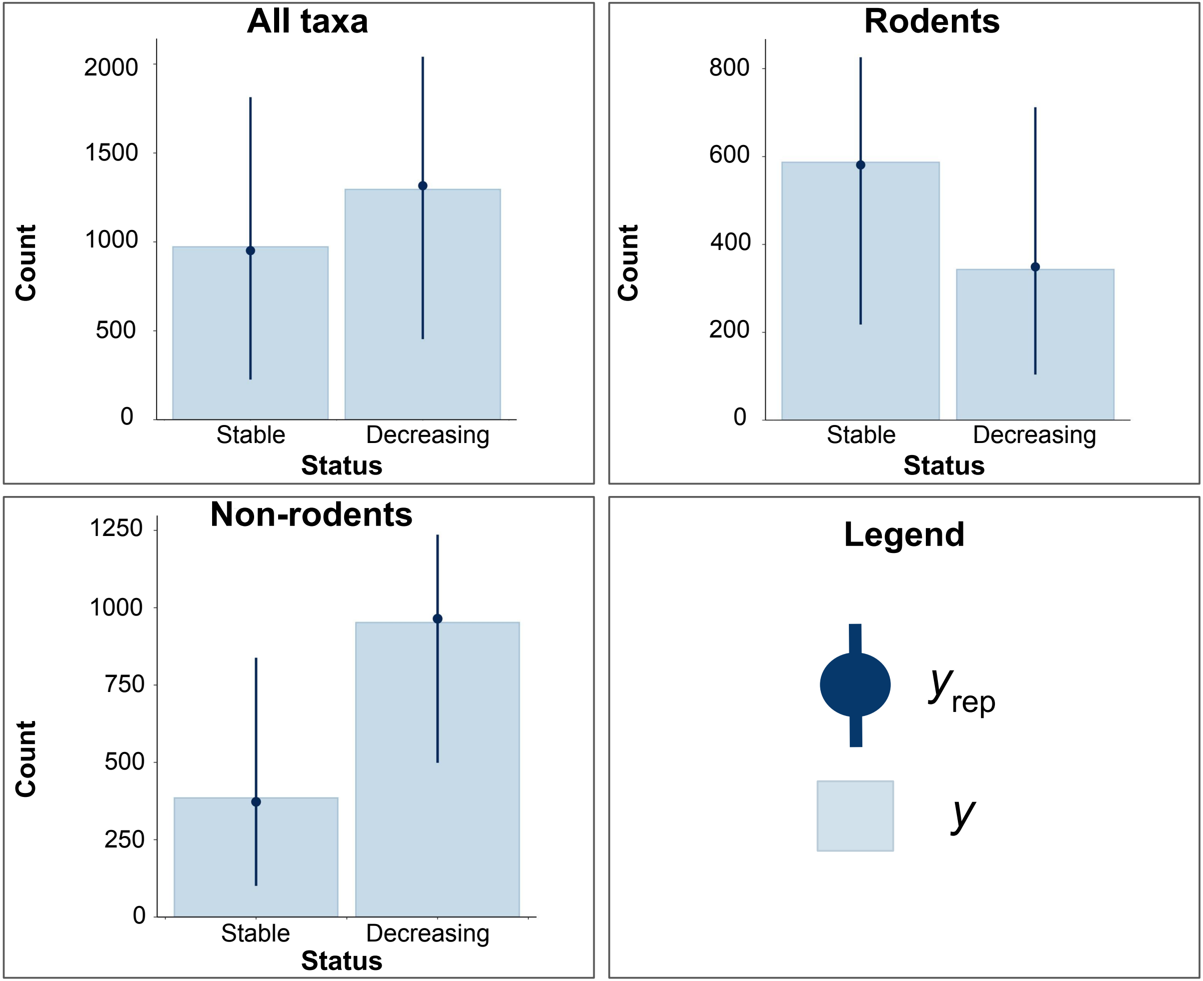

All taxa
2000
1500
1000
500
0
Count
Stable
Decreasing
Status
Rodents
800
600
400
200
0
Count
Stable
Decreasing
Status
Non-rodents
1250
1000
750
500
250
0
Count
Stable
Decreasing
Status
Legend
$y_{\text{rep}}$
$y$

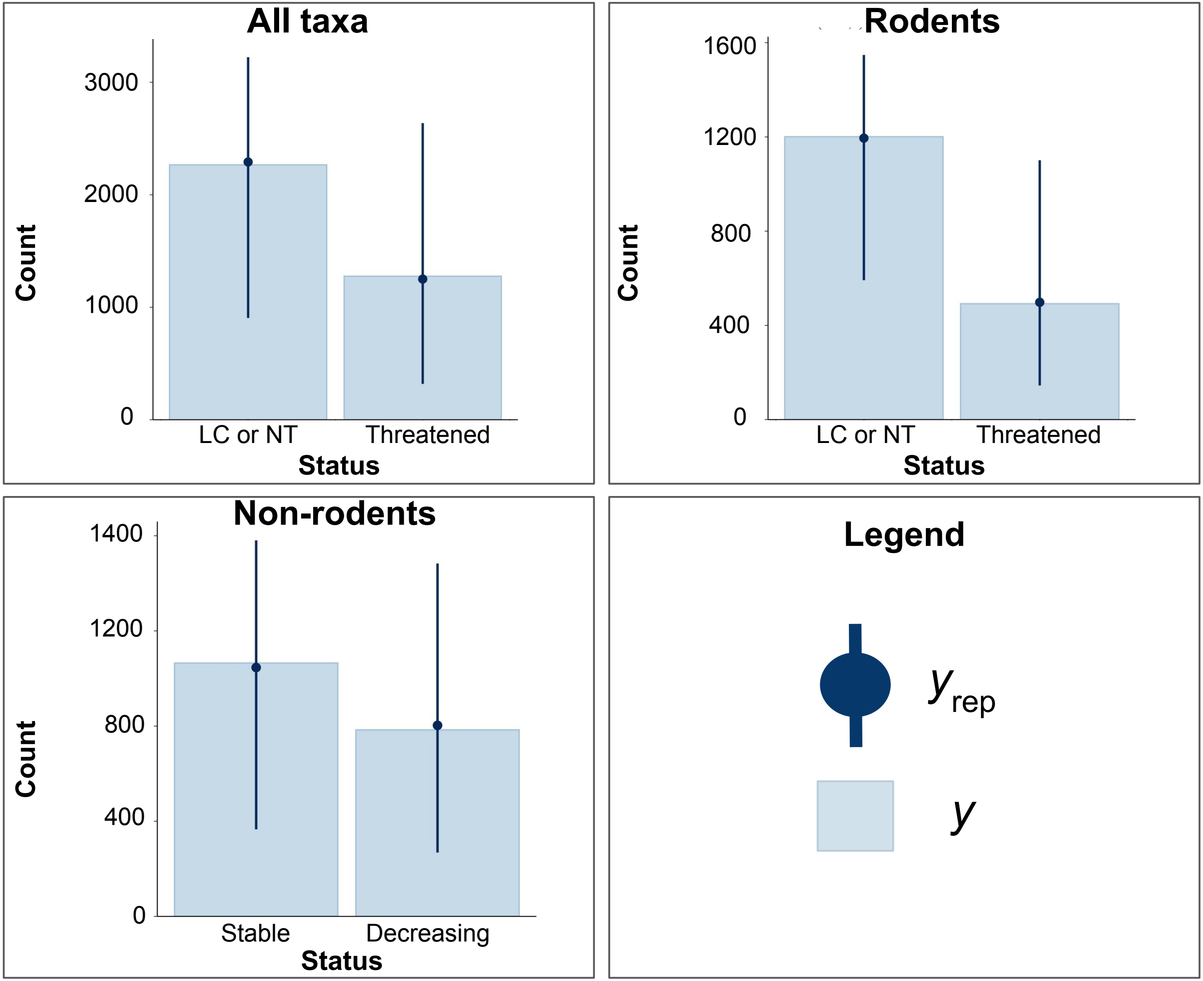

All taxa
Count
3000
2000
1000
0
LC or NT
Threatened
Status
Rodents
Count
1600
1200
800
400
0
LC or NT
Threatened
Status
Non-rodents
Count
1400
1200
800
400
0
Stable
Decreasing
Status
Legend
$y_{rep}$
$y$

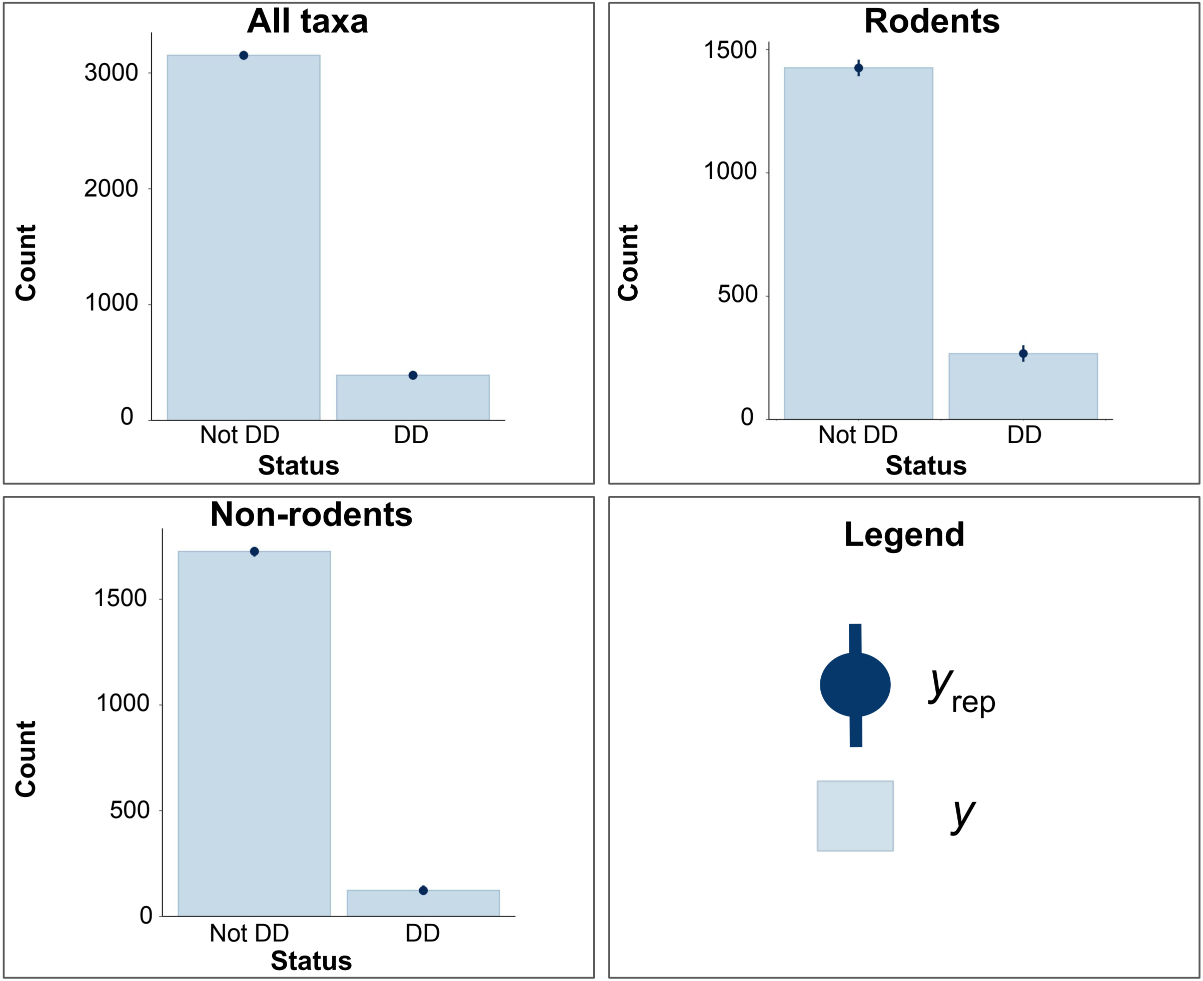

All taxa
Count
3000
2000
1000
0
Not DD
DD
Status
Rodents
Count
1500
1000
500
0
Not DD
DD
Status
Non-rodents
Count
1500
1000
500
0
Not DD
DD
Status
Legend
$y_{rep}$
$y$

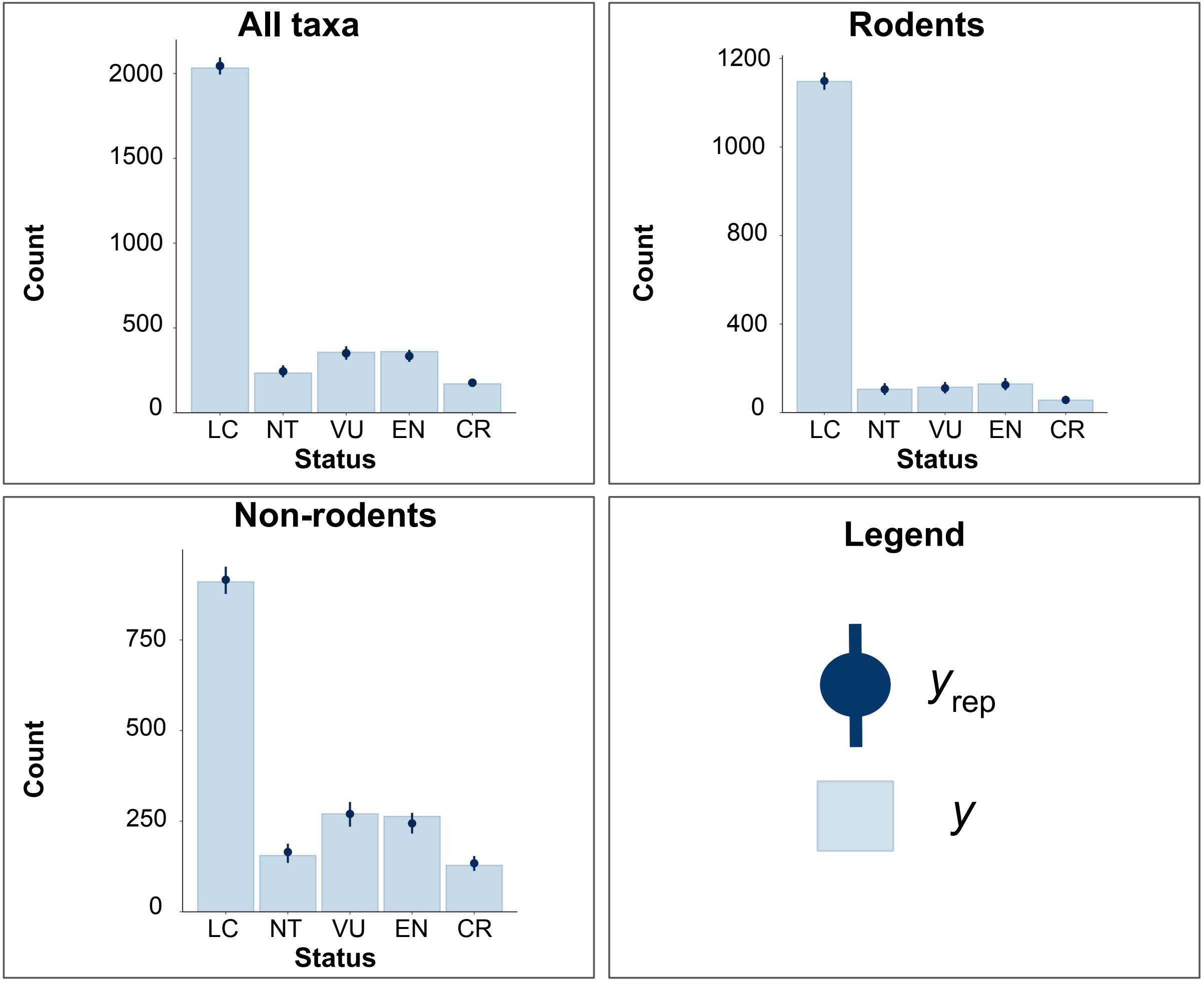

All taxa
Count
2000
1500
1000
500
0
LC
NT
VU
EN
CR
Status
Rodents
Count
1200
1000
800
400
0
LC
NT
VU
EN
CR
Status
Non-rodents
Count
750
500
250
0
LC
NT
VU
EN
CR
Status
Legend
$y_{rep}$
$y$

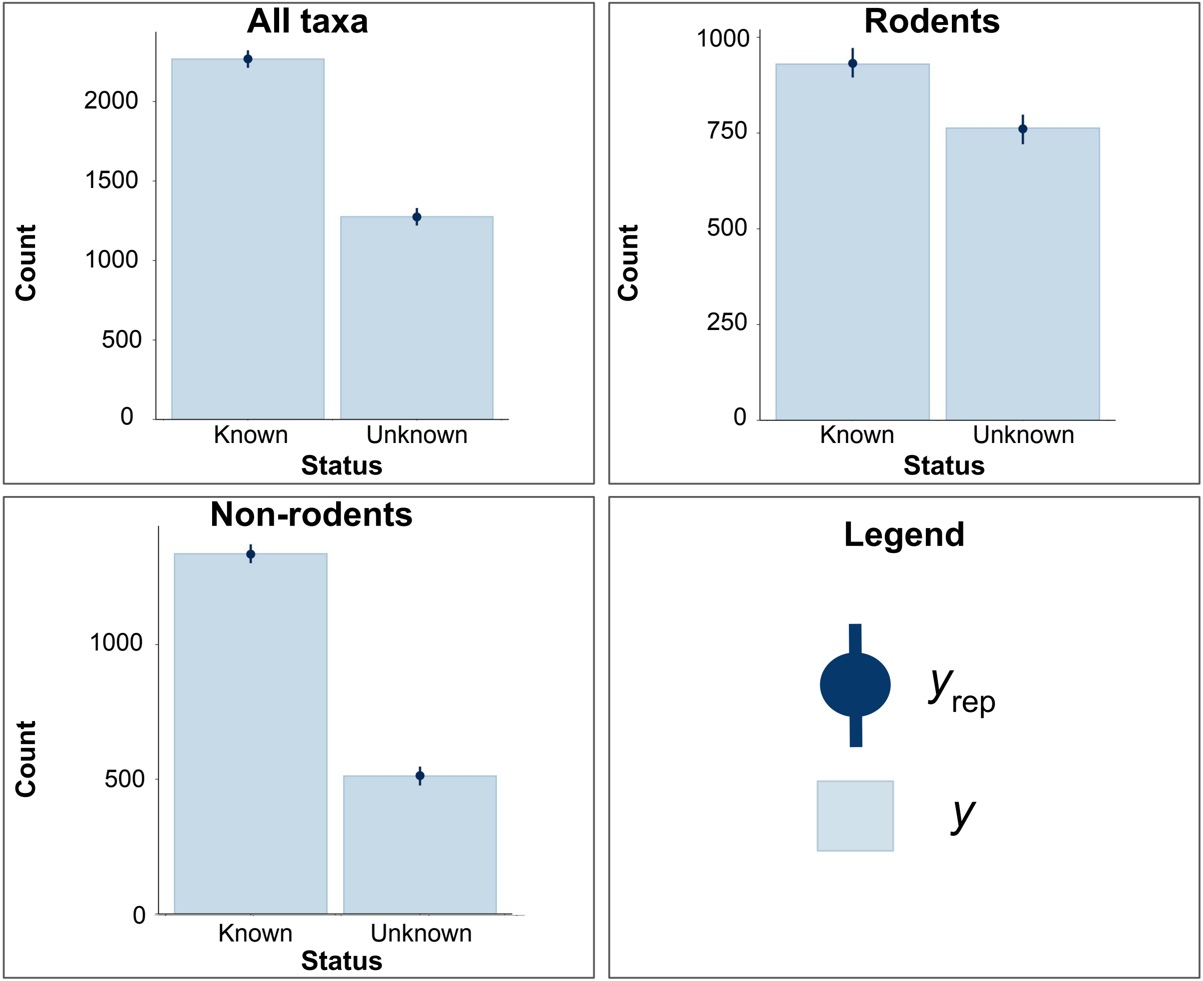

All taxa
Count
2000
1500
1000
500
0
Known
Unknown
Status
Rodents
Count
1000
750
500
250
0
Known
Unknown
Status
Non-rodents
Count
1000
500
0
Known
Unknown
Status
Legend
$y_{rep}$
$y$

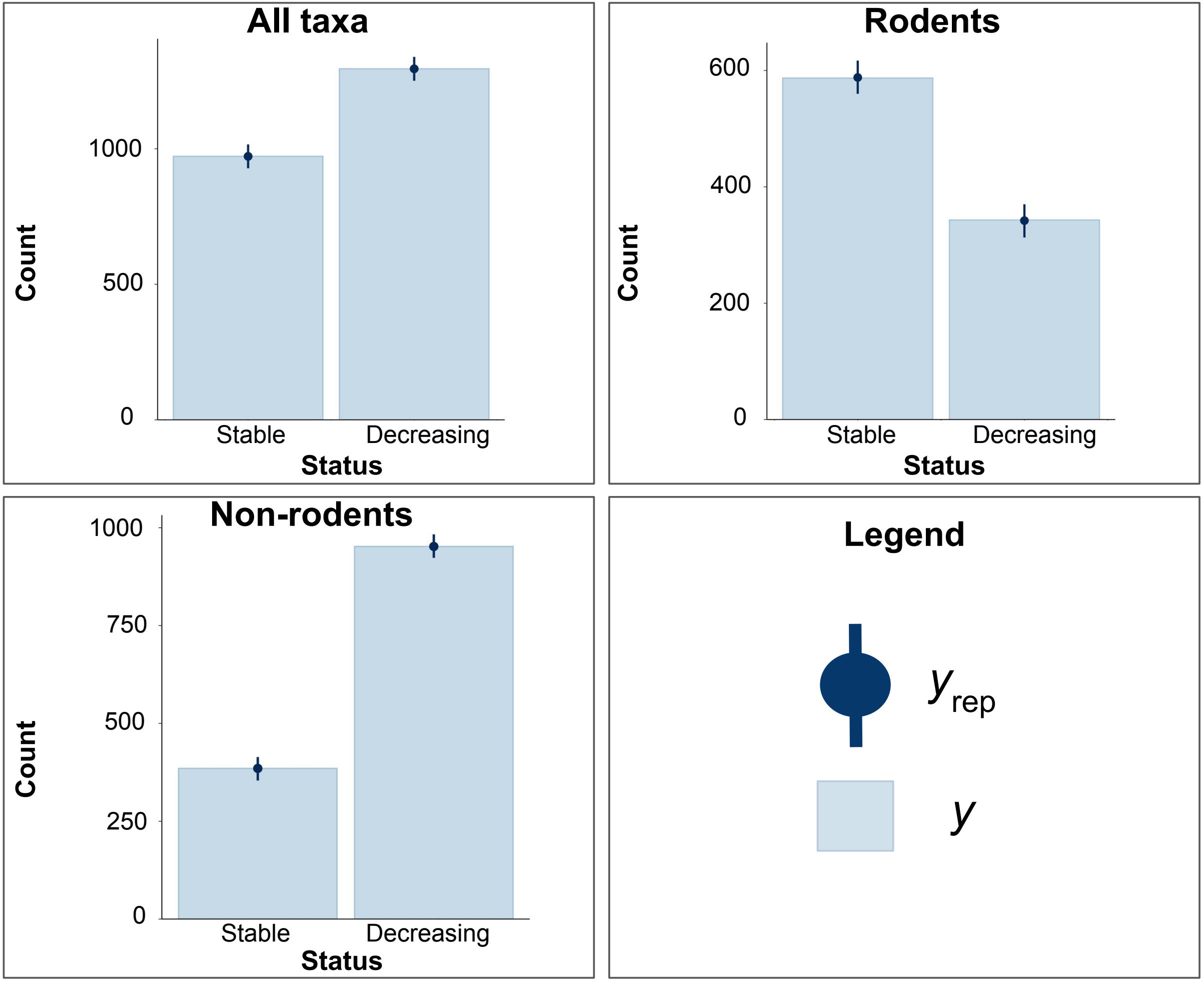

All taxa
Count
1000
500
0
Stable
Decreasing
Status
Rodents
Count
600
400
200
0
Stable
Decreasing
Status
Non-rodents
Count
1000
750
500
250
0
Stable
Decreasing
Status
Legend
$y_{rep}$
$y$

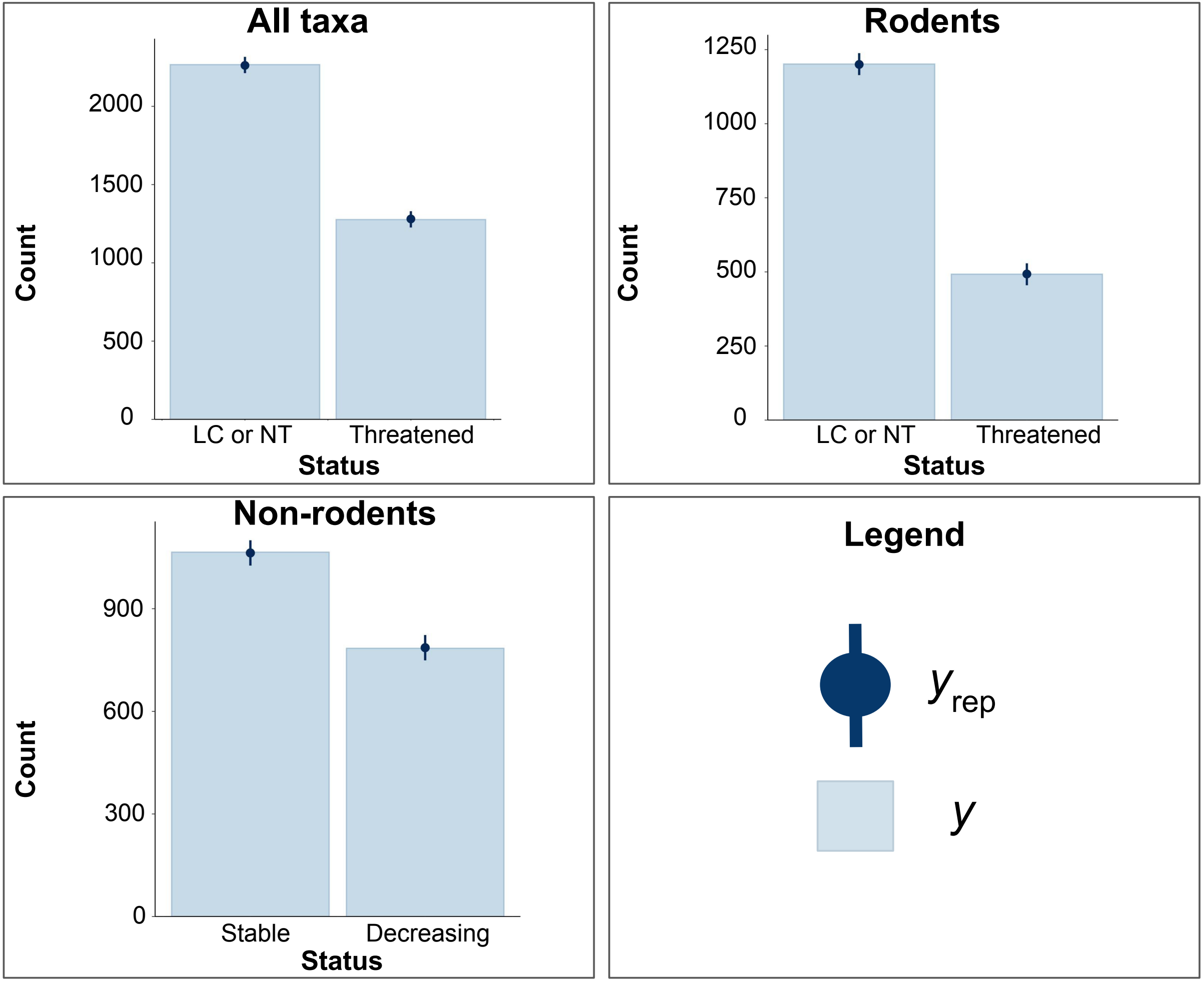

All taxa
Count
2000
1500
1000
500
0
LC or NT
Threatened
Status
Rodents
Count
1250
1000
750
500
250
0
LC or NT
Threatened
Status
Non-rodents
Count
900
600
300
0
Stable
Decreasing
Status
Legend
$y_{rep}$
$y$
