## Supplementary Fig. 11 for "Complex relationships between subterranean habitat usage and extinction risk in mammals"

### Posterior distributions of effect sizes and 89% CIs: Threatened status (VU and above vs. NT and below; DD species treated as threatened) as response

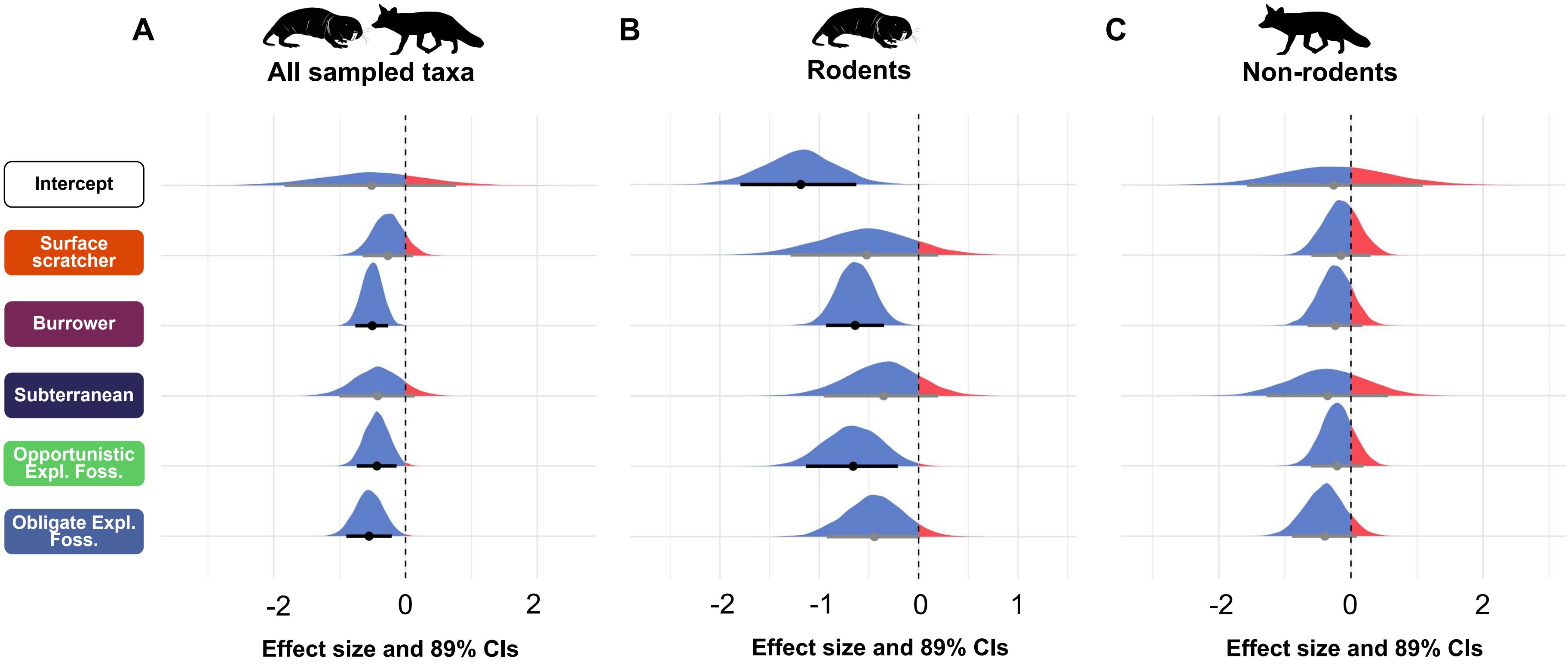
